# Two lignin-bound dirigent proteins of Norway spruce enhance lignin polymerization

**DOI:** 10.64898/2026.12.19.775463

**Authors:** Kaija Porkka, Maarit H. Lahtinen, Ruijie Wu, Rabah Soliymani, Santeri Kankaanpää, Sami-Pekka Hirvonen, Sami Heikkinen, Risto I. Korpinen, Enni Väisänen, Xueyang Zhang, Anna S. Borisova, Teemu H. Teeri, Gunnar Wingsle, Chunlin Xu, Tanja Paasela, Kaisa Marjamaa, Anna Happonen

## Abstract

One of the most debated areas in lignin biosynthesis is polymerization. The currently favoured model states that lignin polymerization is a random chemical coupling reaction, with dirigent proteins (DIRs) having no role. In a cell culture of Norway spruce, certain DIRs bind non-covalently to extracellular lignin. Two lignin-bound DIRs led to a remarkable increase in synthetic lignin polymerization yields from coniferyl alcohol with horseradish peroxidase or fungal *Trametes* laccase. No clear effects were detected on linkage proportions in lignin polymers, or on dimeric pinoresinol isolated from the reaction mixture. The spruce DIRs enhanced polymerization of other canonical monolignols, even after boiling. Our data show that in Norway spruce, lignin-binding DIRs contribute to lignin polymerization, not by regulating the linkage structures, but with a different mechanism.

## Main text

Lignin, a phenolic polymer, is one of the most abundant biopolymers, and especially abundant in woody cell walls, where it strengthens the cell wall structure. Understanding the biosynthesis of lignin is of high importance for plant biology, but also for utilization of plant biomasses as raw materials, since lignin affects material properties of wood products. There are still several phenomena in lignin biosynthesis that need clarification. One of them is lignin polymerization. Monolignol activation takes place via phenoloxidase (laccase and/or peroxidase) -catalyzed oxidation of monolignols to phenolic radicals, which then couple non-enzymatically (*1–5*). Based on the characteristics of wood lignin and *in vitro* produced synthetic lignins (DHPs), polymerization is thought to occur in a random manner, and the polymer properties are dictated by the availability and spatial concentrations of monolignols and oxidizing enzymes (*6*). An opposing view states that there are so-called dirigent protein (DIR) sites that guide how coupling of two radicals occurs (*7, 8*). DIRs are frequently observed in lignifying plant cells and tissues (*8–12*). They do not have enzymatic activity but bind and orient phenolic radicals guiding the stereoselective linkage formation of plant defense-related compounds, dimeric lignans (*7*). In phylogenetic analyses, DIRs group into several subfamilies (*10, 13*), of which a few DIRs have been biochemically characterized. DIR-a subfamily includes DIRs that guide stereoselective formation of pinoresinol, and DIR-b/d subfamily those involved in isoflavene and pterocarpan (*14*), and gossypol formation (*15*). The evidence of involvement of DIRs in guiding the linkage structure of lignin has been weak. Recently, DIR-e subfamily DIRs were found to be essential in lignin formation in Casparian strips in root endodermis (*11, 16–18*), providing a clear indication of their involvement in lignin synthesis. It is of note that while lignans are optically active, lignin is not.

We have used a Norway spruce (*Picea abies* L. Karsten) cell culture that produces extracellular lignin (ECL) as a model for lignin biosynthesis (*12, 19–21*). The linkage structure of ECL is intermediate between native wood lignin and synthetically produced DHPs (*21–23*), and the monolignol biosynthesis pathway is similar to that in developing wood (xylem) of spruce stems (*24*). ECL was observed to contain non-covalently attached phenoloxidases (*21, 24, 25*), which are different than those soluble in the culture medium (*21*). This observation is indicative of specific binding, unlike unproductive enzyme absorption that occurs between hydrolytic enzymes and lignins during biomass processing (*26, 27*). Lignin-bound peroxidases were able to oxidize the lignin polymer and produce natural-like lignin in cell suspension cultures *in vivo*, and also *in vitro* (*21*). The lignin-binding property of proteins can be important for lignin formation also *in planta*.

### DIRs are bound to Norway spruce ECL

The now-conducted proteomic analysis of the lignin-bound protein fraction revealed seven DIRs bound to ECL, in addition to phenoloxidases and other cell wall modifying enzymes (Table 1, tables S1, S2). In the earlier proteomic analysis, no DIRs were detected among soluble culture medium proteins, but three DIRs were detected in exovesicles isolated from the culture medium of the spruce cell culture (*28*). This finding indicates that exovesicles transport (at least some) DIRs into apoplast, where they bind to cell wall polymers, including lignin. Since the identified DIRs were in proximity to the growing lignin polymer, we wanted to resolve whether any of the DIRs contributes to lignin formation. As the proteins attached to Norway spruce ECL can be extracted with buffered NaCl (*21*, *24, 25*), interaction seems to be non-covalent. Pectic polysaccharides exist bound to ECL (*21*), and some cationic proteins may bind to these negatively charged polymers. DIRs of *Arabidopsis thaliana* which were heterologously produced in tomato cell suspension cultures could be extracted from the cell wall with buffered KCl (*29*) – an observation supporting non-covalent binding.

**Table 1.** Proteins detected in lignin-bound protein fraction of Norway spruce, and their annotated functions. Number and average abundance of unique peptides in biological replicates “A”, “B” and “C” are also shown. Proteins shown are listed based on their putative role in lignin biosynthesis. A wider list of proteins detected is given in table S1. Eggnog annotation “Lignin degradation and detoxification of lignin-derived products” has been given to laccase based on their recognized function in fungi. Here, the term “laccase” is used. Proteins were identified with Orbitrap Astral MS using data-independent acquisition (DIA) and data-dependent acquisition (DDA) positive mode for analysis, respectively. Protein identification was conducted using *Picea abies* 2.0 genome database to which the protein sequence of hybrid white spruce (*P. engelmannii x P. glauca*) PDIR6 (ABD52117.1) was added. This sequence is 99.5% identical to the *P. abies* PaDIR6 sequence, and the peptides detected prove the existence of the corresponding protein in Norway spruce.

| **ID** | **Unique peptides, DIA** |  |  |  | **Unique peptides, DDA** |  |  |  |
|  | **A** | **B** | **C** | **Average abundance** | **A** | **B** | **C** | **Average abundance** |
|---|---|---|---|---|---|---|---|---|
| **Dirigent protein** |  |  |  |  |  |  |  |  |
| PA_chr02_G004976 | 1 | 2 | 0 | 1.44E+07 | 2 | 2 | 0 | 2.39E+05 |
| PA_chr05_G000192 | 5 | 2 | 4 | 6.43E+07 | 3 | 0 | 3 | 6.74E+05 |
| PA_chr05_G000196 | 3 | 2 | 2 | 1.08E+07 | 2 | 1 | 0 | 2.10E+05 |
| PA_chr05_G000198 |  |  |  |  | 0 | 2 | 0 | 4.84E+04 |
| PA_chr05_G000213 | 1 | 2 | 0 | 5.46E+07 |  |  |  |  |
| PA_chr05_G000214 | 1 | 0 | 1 | 2.28E+07 | 2 | 0 | 2 | 6.63E+05 |
| PDIR6 | 3 | 3 | 3 | 2.97E+07 | 2 | 0 | 1 | 7.37E+05 |
| **Laccase** |  |  |  |  |  |  |  |  |
| PA_chr03_G007138 |  |  |  |  | 1 | 1 | 0 | 4.17E+05 |
| PA_chr03_G007158 | 1 | 2 | 1 | 2.54E+08 |  |  |  |  |
| PA_chr03_G007162 | 6 | 8 | 2 | 1.49E+08 | 4 | 8 | 2 | 3.01E+06 |
| PA_chr05_G001954 |  |  |  |  | 1 | 0 | 1 | 2.44E+05 |
| PA_chr05_G002061 | 1 | 1 | 0 | 8.84E+05 |  |  |  |  |
| PA_chr05_G002076 | 2 | 4 | 1 | 3.74E+08 | 3 | 3 | 0 | 8.68E+05 |
| PA_chr05_G002077 | 1 | 1 | 1 | 6.32E+07 | 2 | 3 | 1 | 1.59E+06 |
| PA_chr05_G002081 |  |  |  |  | 0 | 0 | 2 | 1.20E+05 |
| PA_chr05_G002091 | 5 | 0 | 0 | 1.11E+06 |  |  |  |  |
| PA_chr05_G003979 |  |  |  |  | 0 | 3 | 0 | 2.73E+05 |
| PA_chr05_G003993 | 1 | 2 | 0 | 3.07E+06 | 0 | 1 | 1 | 5.35E+04 |
| **Peroxidase** |  |  |  |  |  |  |  |  |
| PA_chr02_G000828 | 0 | 0 | 2 | 9.92E+04 |  |  |  |  |
| PA_chr02_G004792 |  |  |  |  | 0 | 2 | 0 | 5.12E+04 |
| PA_chr04_G005174 | 2 | 2 | 1 | 7.08E+06 | 1 | 2 | 0 | 1.99E+07 |
| PA_chr05_G001706 | 2 | 0 | 1 | 1.88E+05 |  |  |  |  |
| PA_chr06_G003891 | 1 | 1 | 1 | 1.78E+09 | 3 | 0 | 3 | 4.17E+05 |
| PA_chr06_G003893 | 1 | 1 | 0 | 5.72E+05 | 0 | 0 | 2 | 5.13E+04 |
| PA_chr06_G003930 | 1 | 1 | 2 | 6.97E+08 | 4 | 3 | 5 | 1.98E+06 |
| PA_chr06_G003937 | 7 | 4 | 5 | 5.32E+07 | 6 | 2 | 6 | 5.57E+06 |
| PA_chr06_G003942 | 2 | 1 | 2 | 7.64E+07 | 1 | 0 | 2 | 6.90E+04 |
| PA_chr07_G003264 | 2 | 0 | 0 | 2.16E+06 |  |  |  |  |
| PA_chr07_G005203 | 1 | 0 | 1 | 7.83E+07 | 1 | 2 | 3 | 4.91E+05 |
| PA_chr07_G005204 | 1 | 1 | 1 | 2.62E+07 |  |  |  |  |
| PA_chr08_cUL0030_G000013 | 2 | 0 | 3 | 3.87E+06 | 1 | 0 | 2 | 1.18E+05 |
| PA_chr08_cUL0030_G000019 |  |  |  |  | 0 | 0 | 2 | 6.15E+04 |
| PA_chr08_G000673 | 1 | 1 | 0 | 7.57E+07 |  |  |  |  |
| PA_chr08_G000674 | 2 | 2 | 2 | 7.96E+07 | 2 | 4 | 3 | 2.10E+06 |
| PA_chr08_G003242 | 9 | 9 | 8 | 1.39E+08 | 8 | 5 | 5 | 3.62E+06 |
| PA_chr08_G004441 | 1 | 0 | 4 | 1.05E+07 | 5 | 0 | 5 | 1.24E+06 |
| PA_chr12_G002033 | 2 | 0 | 3 | 2.81E+08 |  |  |  |  |
| PA_chr12_G002034 |  |  |  |  | 1 | 3 | 2 | 3.60E+06 |
| PA_chr12_G002036 | 0 | 1 | 1 | 1.68E+08 |  |  |  |  |
| PA_chr12_G002037 | 1 | 1 | 1 | 1.01E+07 | 1 | 3 | 0 | 1.25E+05 |
| PA_chr12_G002054 |  |  |  |  | 2 | 0 | 1 | 1.08E+05 |
| PA_chr12_G002073 | 1 | 0 | 1 | 6.19E+07 | 0 | 0 | 2 | 5.65E+04 |

Two DIRs which were bound to lignin (Table 1, tables S1, S2) and are induced in lignin-forming conditions (*12*; fig. S1) were selected for further focus. Verified nucleotide sequences were 99% identical with *PDIR5* (DQ395245.1) and *PDIR6* (DQ395246.1) of hybrid white spruce (*Picea engelmannii* x *Picea glauca*), respectively; these belong to the DIR-a subfamily (*30*). The Norway spruce *DIR* cDNAs were named accordingly as *PaDIR5* (MA_84713g0010) and *PaDIR6* (MA_10436984g0050). Sequences encoded proteins of 196 and 195 amino acids with predicted 30 and 29 amino acid signal sequences, respectively. The pairwise sequence identity was 83.6%. Predicted molecular masses for mature polypeptides were 18.5 and 18.4 kDa, and calculated isoelectric points 7.94 and 6.19 for PaDIR5 and PaDIR6, respectively. Both DIRs have four similar predicted N-glycosylation sites (fig. S2).

PaDIR5 and PaDIR6 were successfully produced in *Pichia pastoris*, and purified by affinity chromatography using a vector-encoded C-terminal His-tag (see materials and methods in supplementary materials). Denaturing SDS-PAGE analysis showed a main diffuse band at 40–45 kDa for both DIRs characteristics of differentially glycosylated isoforms (fig. S3A; *31*). Deglycosylation with PNGase F revealed bands at ∼27 and ∼29 kDa (PaDIR5) and ∼26 and ∼30 kDa (PaDIR6), an observation suggesting that some glycosylation moieties still remained. Similar type of glycosylation behaviour has been observed in *Arabidopsis* AtDIR6 after heterologous production in *P. pastoris* (*31*).

Of *Arabidopsis* DIRs, the closest homolog for both spruce DIRs with 46.6% identity and 63.5% similarity was the (–)-pinoresinol-forming AtDIR6 comprising 189 amino acids. Alignment of the spruce sequences with those guiding stereoselective formation of (+)- or (–)-pinoresinol shows that PaDIR6 contains the six conserved amino acids present in (+)-pinoresinol-forming DIRs (*32*), whereas PaDIR5 contains five of these (fig. S2). *Arabidopsis* DIRs required for Casparian strip lignification (*17*) have partial conservation in these amino acids (fig. S2).

### Spruce DIRs enhance synthetic lignin (DHP) polymerization

To investigate whether spruce DIRs affect lignin formation, DIRs were individually used in DHP polymerization assays from coniferyl alcohol (CA) using a fungal *Trametes hirsuta* laccase (LAC) and horseradish peroxidase (HRP) as oxidative enzymes. Intriguingly, DHP yields increased 1.7–10-fold with LAC (Fig. 1A, Table 2) and 1.3–3.4-fold with HRP (table S3) in reactions supplemented with either of the spruce DIR as compared to control reactions with buffer supplementation. Bovine serum albumin (BSA), a control protein, had an inconsistent, at most two-fold effect (Table 2, table S3). When boiled DIRs were used in reactions supplemented with LAC, lignin polymerization yields increased to levels ∼70% (63–79%) of those with native DIRs (Table 2). Morphology of DHPs was different when the reaction mixtures were supplemented with the additional protein (DIR/BSA/boiled DIR) as compared to control reactions (Fig. 1A). A negligible precipitate was formed when only DIR, but no phenoloxidase, was added to the DHP production mixture (Table 2). This finding indicates that the DIRs did not oxidize CA on their own, no traces of co-purified *Pichia* phenoloxidases existed in the DIR preparations, and increased precipitate formation was not due to precipitation of the added proteins (which represent ∼1.5% of the substrate mass). Similarly, cotton DIRs that guide enantioselective coupling of hemigossypol to (+)- and (–)-gossypol increase yields of LAC-catalyzed *in vitro* coupling as compared to reactions with LAC only (*15*).

**Fig. 1.**
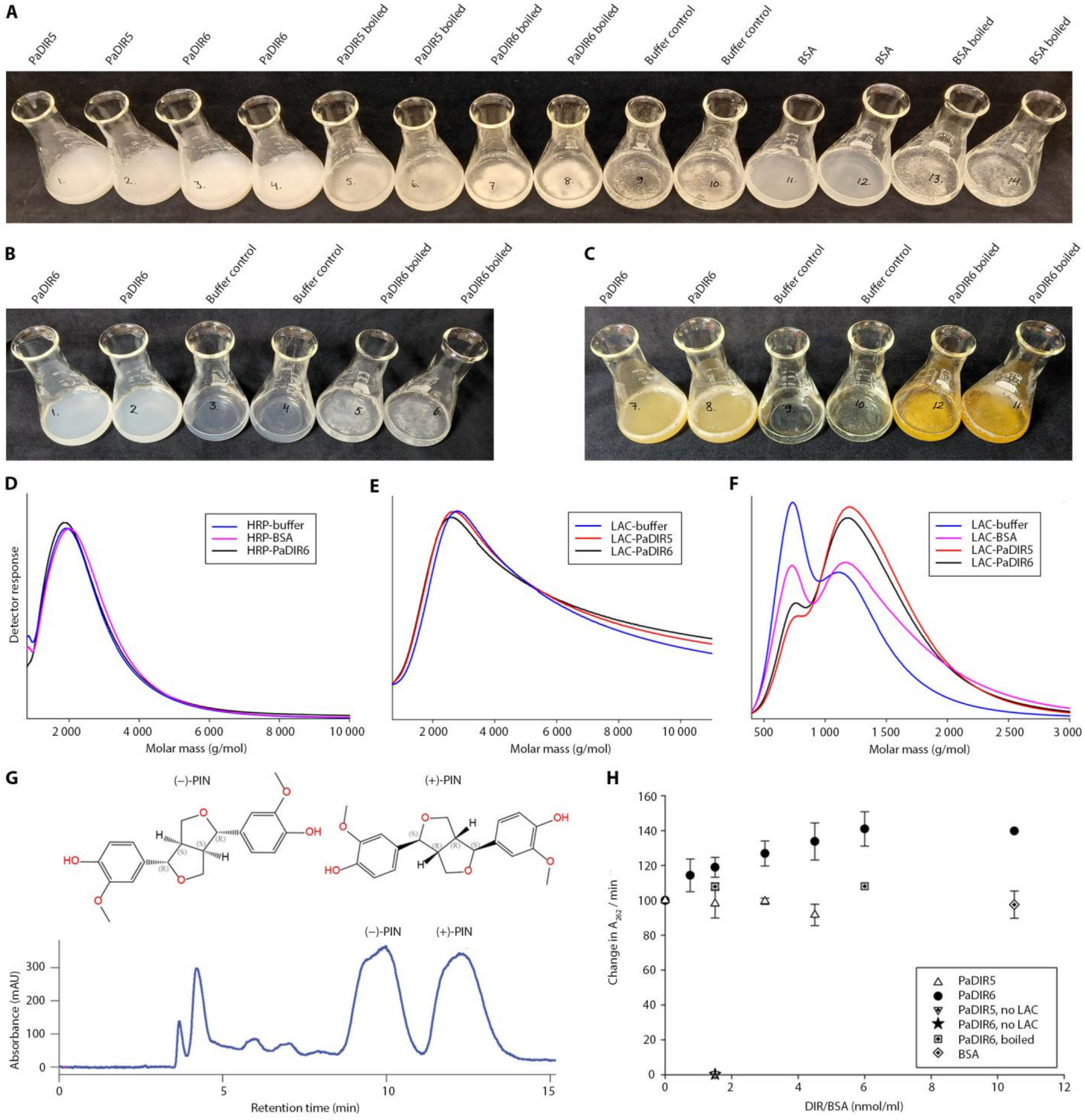
Norway spruce dirigent proteins (DIRs) enhance synthetic lignin (DHP) production. **(A–C)** Spruce DIRs enhance *Trametes hirsuta* laccase (LAC)-catalyzed DHP formation from **(A)** coniferyl alcohol (CA), **(B)** *p*-coumaryl alcohol, and **(C)** a mixture (9:1) of sinapyl alcohol and CA. DHPs are visible as homogenous compounds in the solution or as precipitates. **(D–F)** Molecular weights of DHPs determined by size exclusion chromatography (Method 2). Spruce DIRs did not affect molecular weights of DHPs at higher dose (13.3 nkat/mL) of **(D)** horseradish peroxidase (HRP) or **(E)** LAC. **(F)** DIRs increased molecular weights of DHPs at a lower dose of LAC (0.053 nkat/mL). DHPs were produced without or with DIRs. Control DHP reactions contained the corresponding volume of buffer or BSA. **(G)** Chiral HPLC analysis of pinoresinol enantiomers isolated from the soluble part of the DHP production mixture containing CA, HRP, H_2_O_2_ and PaDIR6. Pinoresinol was present as a racemic mixture. **(H)** PaDIR6, but not PaDIR5, boosts CA oxidation by LAC in a spectrophotometric assay in comparison to control reactions with no DIR/BSA addition. Boiling the DIR abolishes this boosting. Control values were set as 100. Average (± stdev) of two experiments with DIRs from two independent protein batches.

**Table 2.** Spruce dirigent proteins (DIRs) increase yields of synthetic lignins (DHPs) from coniferyl alcohol. Yields of DHPs obtained in four separate production experiments with an endwise method using *Trametes hirsuta* laccase (LAC, 0.053 nkat/mL) as an oxidative enzyme with or without spruce DIR (PaDIR5 or PaDIR6) supplementation. DIRs were tested untreated, or after boiling. Control DHPs were produced with addition of the corresponding volume of buffer or bovine serum albumin (BSA). DHPs were freeze-dried, and weighed. The results are expressed as a percentage of the initial mass of coniferyl alcohol used as a substrate. When two independent DHPs were synthesized in the same production experiment, the yield is given as an average ± SE (*n*=2). Statistical significance of the differences in the DHP yields was assessed after logit transformation by one-way ANOVA followed by Dunnett’s post hoc test to compare each treatment with the buffer-supplemented control (Ctrl). Treatments statistically significantly different from control (*p*<0.05) are marked with a star (*). Batches 1–4, separate DHP production experiments. † Single DHP.

| **Lignin / Supplement** | **Yield (wt% of coniferyl alcohol)** |  |  |  |
|  | **Batch** |  |  |  |
|  | **1** | **2** | **3** | **4** |
|---|---|---|---|---|
| DHP / buffer (Ctrl) | 7.4 ± 2.1 | 13.3† | 35.4 ± 7.0 | 12.0 ± 1.2 |
| DHP / BSA | 13.6 ± 1.1 |  | 25.5 ± 2.9 |  |
| DHP / BSA, boiled |  |  | 11.4 ± 7.2 |  |
| DHP / PaDIR5 | 68.2* ± 9.8 | 62.7 ± 1.0 | 60.6 ± 11.9 | 86.8* ± 2.5 |
| DHP / PaDIR5, boiled |  |  | 47.4 ± 2.6 |  |
| DHP / PaDIR5, no LAC |  |  |  | 1.6* ± 0.5 |
| DHP / PaDIR6 | 74.1* ± 10.4 | 64.3 ± 2.9 | 72.3 ± 1.8 | 71.8* ± 7.2 |
| DHP / PaDIR6, boiled |  | 40.2† | 56.8 ± 12.7 |  |
| DHP / PaDIR6, no LAC |  |  |  | 1.3* ± 0.07 |

Polymerization of other canonical monolignols, *p*-coumaryl and sinapyl alcohol, was also enhanced by DIR supplementation (Fig. 1B, C). As sinapyl alcohol is not present in Norway spruce, the data suggest that the spruce DIRs can enhance polymerization of phenolic compounds independent of the species of their origin. DIRs that stereoselectively guide linkage formation in pinoresinol synthesis, on the contrary, are strictly specific for the substrate whose coupling they guide (*7, 33*). Since the spruce DIRs were able to enhance polymerization of several phenolic compounds (Fig. 1A–C), DIRs are likely to bind to formed polymers post-coupling. This idea is in line with a hypothesis that DIRs can be selective anchoring points for lignins of distinct chemistry (*5*). Anchoring of the growing lignin polymer in the cell wall could create localized areas with rapid consumption of monolignols in lignin polymerization — enhanced polymerization would create a sink and draw diffusion of monolignols to these sites —a process further enhancing polymer formation.

Lignification initiation sites have been hypothesized to be composed of arrays of DIR-like proteins guiding the initial assembly of monolignols (*8*). In accordance, certain DIRs localize in the middle lamellae and the S1 layer of secondary cell walls of *Forsythia intermedia*, i.e., at sites where lignin polymerization initiates (*9*). To investigate whether the spruce DIR can facilitate initiation of lignin formation, DHP formation was followed during time. Visible polymer was detected first in flasks supplemented with BSA, then in controls with buffer supplementation, and lastly in those supplemented with PaDIR6 (fig. S4). The result does not support the idea of DIRs being initiation sites for lignin formation, instead, DIRs could lead to delayed lignin nucleation but facilitate faster subsequent polymer growth.

### Spruce DIRs do not regulate linkage structures during radical coupling

Certain DIRs guide stereoselective coupling of CA radicals during lignan (e.g. pinoresinol) and neolignan synthesis (*7, 34*), by stabilizing radicals prior to coupling (*33*). If a DIR guided the formation of a specific linkage (e.g. β–β’; fig. S5), that linkage would be formed first and its proportion would increase relative to the others, provided the molecular weight of the DIR-supplemented DHP was not higher than that of the control DHP. 2D ^1^H-^13^C HSQC_0_ NMR analysis showed that linkage proportions in DHPs produced from CA with or without DIRs were indistinguishable within the measurement variation (CV≤14%), with some differences in the proportions depending on the phenoloxidase used (Table 3). SEC analysis showed that the molecular weights of DHPs were similar to those in control reactions (Fig. 1D, E, fig. S6, tables S4, S5A). Later experiments showed that DIR-enhanced LAC activity initially used for DHP production consumed all substrate (>90%) already in the first four hours. Thus, the molecular weights of the NMR-analyzed, LAC-catalyzed polymers were from the reaction time 4 h, after which the polymers could not have extended due to shortage of the substrate. For this reason, the LAC dosage used in the following DHP production experiments was reduced to ensure that the substrate did not limit the reaction. HRP-produced DHPs, however, presented polymers formed during the 24-h reaction time, since the substrate (CA) was still abundantly available at the time of the reaction stop (Table S3, fig. S7). These data suggest that neither spruce DIR guides stereoselective coupling between CA radicals. DHPs produced later with a lower dose of LAC had molecular weights slightly higher (1.25–2-times) than those in control DHPs (Fig. 1F, table S5B, S5C).

**Table 3.**
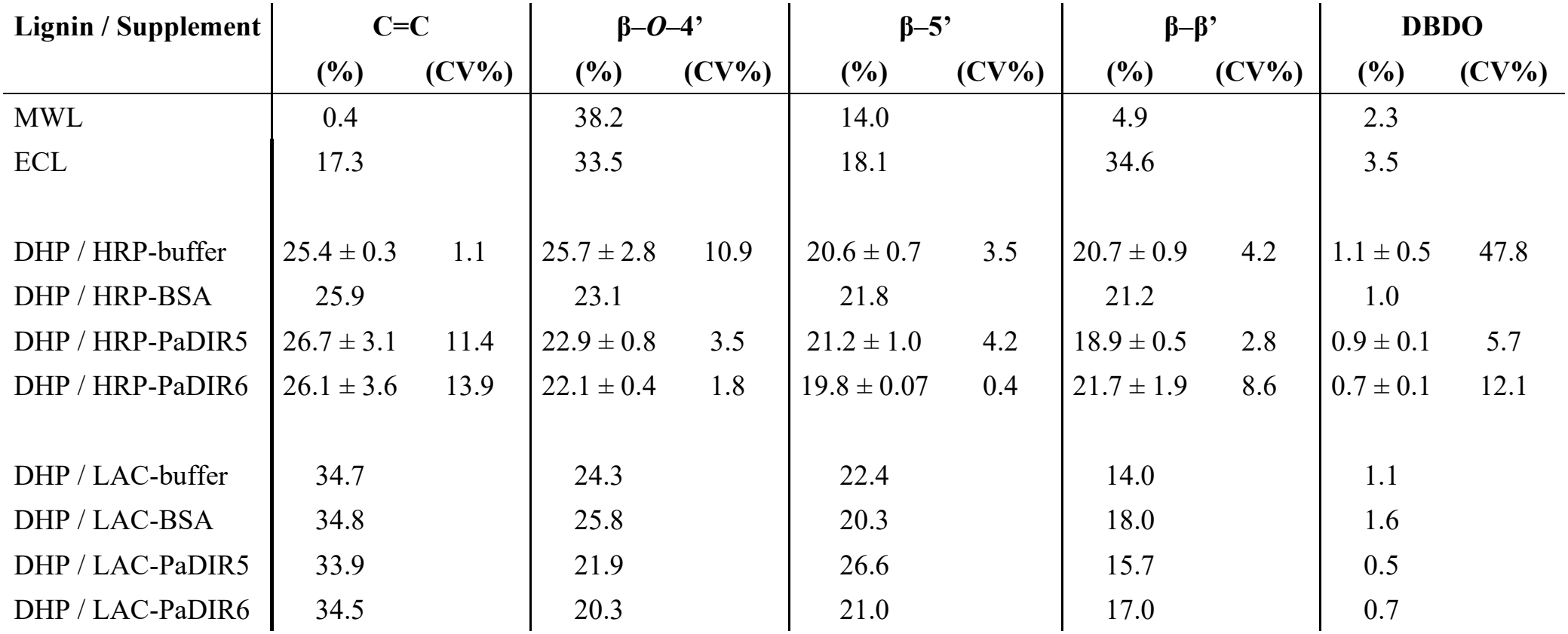
Structural composition of natural and synthetic lignin samples (DHPs) determined using 2D HSQC_0_ NMR method. DHPs were produced from coniferyl alcohol with *Trametes hirsuta* laccase (LAC) or horseradish peroxidase (HRP) as an oxidative enzyme (13.3 nkat/mL) without or with dirigent protein (DIR) supplementation. Control DHPs were produced with addition of the corresponding volume of buffer or bovine serum albumin (BSA). Columns give proportions of the C=C structure and four main lignin substructures as percentages of the total 2D NMR signal from the structures normalized in relation to aromatic G2 signal (carbon-2-H from guaiacyl unit). MWL, milled wood lignin; ECL, extracellular lignin. DBDO, dibenzodioxocin (5′–5″/α–O–4, β–O–4″).

| **Lignin / Supplement** | **C=C** |  | **β–*O*–4’** |  | **β–5’** |  | **β–β’** |  | **DBDO** |  |
|  | **(%)** | **(CV%)** | **(%)** | **(CV%)** | **(%)** | **(CV%)** | **(%)** | **(CV%)** | **(%)** | **(CV%)** |
|---|---|---|---|---|---|---|---|---|---|---|
| MWL | 0.4 |  | 38.2 |  | 14.0 |  | 4.9 |  | 2.3 |  |
| ECL | 17.3 |  | 33.5 |  | 18.1 |  | 34.6 |  | 3.5 |  |
| DHP / HRP-buffer | 25.4 ± 0.3 | 1.1 | 25.7 ± 2.8 | 10.9 | 20.6 ± 0.7 | 3.5 | 20.7 ± 0.9 | 4.2 | 1.1 ± 0.5 | 47.8 |
| DHP / HRP-BSA | 25.9 |  | 23.1 |  | 21.8 |  | 21.2 |  | 1.0 |  |
| DHP / HRP-PaDIR5 | 26.7 ± 3.1 | 11.4 | 22.9 ± 0.8 | 3.5 | 21.2 ± 1.0 | 4.2 | 18.9 ± 0.5 | 2.8 | 0.9 ± 0.1 | 5.7 |
| DHP / HRP-PaDIR6 | 26.1 ± 3.6 | 13.9 | 22.1 ± 0.4 | 1.8 | 19.8 ± 0.07 | 0.4 | 21.7 ± 1.9 | 8.6 | 0.7 ± 0.1 | 12.1 |
| DHP / LAC-buffer | 34.7 |  | 24.3 |  | 22.4 |  | 14.0 |  | 1.1 |  |
| DHP / LAC-BSA | 34.8 |  | 25.8 |  | 20.3 |  | 18.0 |  | 1.6 |  |
| DHP / LAC-PaDIR5 | 33.9 |  | 21.9 |  | 26.6 |  | 15.7 |  | 0.5 |  |
| DHP / LAC-PaDIR6 | 34.5 |  | 20.3 |  | 21.0 |  | 17.0 |  | 0.7 |  |

Pinoresinol was isolated from the DHP reaction mixtures, and analyzed for chirality. A racemic mixture of both (–)- and (+)-forms was observed (Fig. 1G), an indication further supporting that the two spruce DIRs did not guide stereoselective linkage formation between CA radicals. Also, pinoresinol isolated from the culture medium of the lignin-forming cell culture is racemic (*12*).

### DIRs bind to various lignin preparations

Both spruce DIRs and BSA were observed to bind to DHPs during synthesis (fig. S8). Since DHPs did not contain carbohydrates, binding of DIRs directly to lignin is likely. The observation that the lignin-binding DIRs but not BSA, which also binds to lignin, led to highest DHP yields suggests that it is not only the lignin-binding property of the protein that leads to enhancement of lignin polymerization. Since NaCl inhibits laccase activity (*35*), we were not able to test how salt-induced detachment of DIRs from the growing DHP would affect lignin polymerization.

The spruce DIRs were observed to bind to isolated birch inner bark lignin and to various industrial lignins (table S6). Additionally, they bound to xylan at high xylan concentration. This attachment may be due to ferulates that are typical for arabinoxylans of grasses and cereals (*36*). No binding to cellulose was detected at any of the concentrations tested, an observation supporting that binding was to a phenolic compound.

### Spruce DIRs form multimers/aggregates after boiling

To investigate how spruce DIRs enhance lignin polymerization after boiling, DIRs were analyzed by native PAGE and circular dichroism (CD) analysis. Migration of boiled DIRs decreased and multiple bands appeared in the upper part of the gel (Fig. 2A), an observation suggesting that bigger DIR multimers or aggregates formed. CD spectra of the native DIRs exhibited characteristics of a β-sheet-rich protein (Fig. 2B, fig. S9A), which is in line with the AlphaFold2-predicted structure (see later). The shape of the spectra stayed somewhat similar after boiling and cooling the protein, but ellipticity values became more negative, which could be indicative to rearrangement of the β-sheet structure, or partial aggregation. In temperature ramping up to 82 °C, a similar negative shift was observed, beginning from ∼55 °C (fig. S9B).

**Fig. 2.**
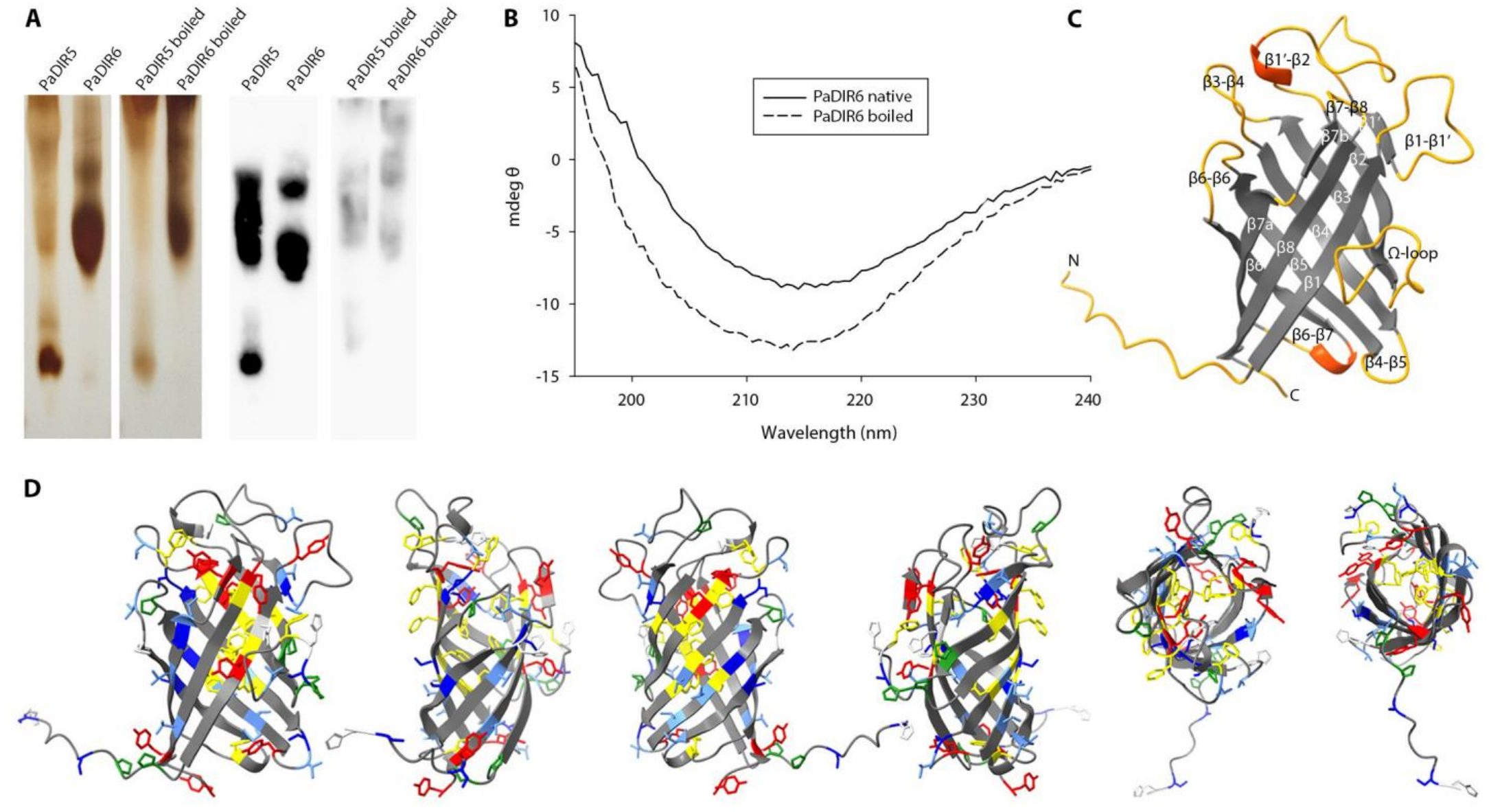
Recombinant Norway spruce DIRs are present as various forms which further aggregate/multimerize after boiling; predicted 3D structures have several putative lignin-binding amino acids on the surface. **(A)** Analysis of PaDIR5 and PaDIR6 with native PAGE (left) and western blot of the same gel (right) show that DIRs exist as several forms. DIRs were analyzed in non-reducing conditions in their native state and after 10 min boiling. **(B)** Circular dichroism spectra of native and boiled PaDIR6 show that boiling leads to a negative shift in ellipticity values at wavelengths 195–240 nm compared to non-boiled sample. **(C)** Predicted tertiary structure of PaDIR6. β-strands and loops have been named. The structure was predicted with AlphaFold2 and visualized with ChimeraX. **(D)** Amino acid residues putatively responsible for non-covalent binding to lignin placed in a predicted 3D model of PaDIR6. The model is rotated around y-axis in 90-degree steps (four first images) and around the x-axis in 180-degree steps (two last images). The amino acids are coloured followingly: His, light gray; Phe, yellow; Pro, green; Ser, blue; Thr, light blue; Tyr, red.

In Forsythia FiDIR1, (+)-pinoresinol-forming capacity is abolished when reaction mixtures are heated above +50 °C (*37*). In AtDIR6, deglycosylation leads to changes in the tertiary structure, and correlates with the loss of (–)-pinoresinol-forming activity (*31*). A specific 3D fold structure seems to be important for stereoselective coupling of CA radicals, but not for enhancement of lignin polymerization (present study). Alternatively, although most of the protein aggregates after heating (Fig. 2A), the residual monomeric/oligomeric fraction may refold and suffice to enhance polymerization.

### PaDIR6 boosts enzymatic CA oxidation

Effects of spruce DIRs on enzymatic CA oxidation were tested with a spectrophotometric method. PaDIR6 increased CA-oxidising activity of both LAC and HRP in a concentration dependent manner, whereas PaDIR5 had no effect (Fig. 1H, fig. S10). While boiling only moderately (∼30%) inhibited enhancement in DHP formation (Table 2), it totally eliminated the ability of PaDIR6 to boost CA oxidation. Unlike reported for *Arabidopsis* Casparian strip DIRs (*17*), neither of the spruce DIRs catalyzed CA oxidation (Fig. 1H). The finding that boiled spruce DIRs enhanced polymer formation but not CA oxidation, indicates that the DIRs act through several separate mechanisms.

### Molecular modelling of spruce DIRs

Determination of the quaternary structure of heterologously produced DIRs is challenging. Some DIRs are proposed to function as dimers (*38, 39*), or tetramers (*31*). Resolving crystal structures then showed that DIR-a subfamily DIRs of pea (*Pisum sativum,* PsDRR206) and *Arabidopsis* (AtDIR6) have an 8-stranded β-barrel tertiary structure and a trimeric quaternary structure (*32, 40*). PsPTS2, a isoflavene-forming DIR of the b/d-subfamily is a dimer of trimers (*14*).

Spruce DIRs migrated as multiple bands in gel electrophoresis indicating the presence of mono- and several oligomers (Fig. 2A, fig. S3B, C). Analytical SEC data supported the finding that both PaDIR5 and PaDIR6 have an oligomeric structure, and boiling leads to increase in the oligomerization degree/aggregation (fig. S11). Since the quaternary structure of the spruce DIRs was not resolved by the used methods, crystallization is needed to resolve the actual structures.

3D structures, hydrophobicity profiles and electrostatic potential of the spruce DIRs were predicted with AlphaFold2, visualized with ChimeraX. PaDIR5 and PaDIR6 structures were compared to those of PsDRR206, AtDIR6, and AtDIR10, a Casparian strip DIR (Fig. 2C, fig. S12–S13). Both PaDIR5 and PaDIR6 were predicted to consist of eight barrel-forming antiparallel β-strands similar to those in other DIRs (fig. S12). Loop and terminal sequences appeared as the most unconfident areas. The β1’–β2 loop, which encompasses the endodermal domain characteristic of Casparian strip DIRs (*13, 17*), is larger in AtDIR10 than in members of the DIR-a subfamily that lack this domain (fig. S12).

Casparian strip DIRs of *Arabidopsis* lack the arginine residue (Arg141 in PsDRR206), whose positively charged side chain has been suggested to stabilize the partial negative charge on the key quinone methide intermediate phenol oxygen, and thus help radical orientation and stereoselective coupling (*13, 32*). This arginine is present in pinoresinol-forming DIRs, the spruce DIRs and also in pterocarpan/isoflavene synthase DIRs (fig. S2).

The 3D fold of the protein influences non-covalent adsorption onto lignin surface (*41, 42*) and peptides containing histidine, phenylalanine, proline, and serine were shown to have the highest affinity to lignin. Electrostatic, hydrophobic and van der Waals interactions and hydrogen bonding are likely to mediate non-covalent protein adsorption (*42*). The dynamic conformation of DIRs in solution may differ from the predicted structure, because the models like AlphaFold have been trained mainly on crystal structures, and crystallization conditions can alter local geometry and natural motion of the protein (*43, 44*). In PsDRR206, a surface-exposed phenylalanine residue was hypothesized to be a hydrophobic anchorpoint and/or interaction site for another protein or growing lignin polymer (*32*). Cysteine, tyrosine and threonine can make covalent bonds with lignin (*45, 46*). Amino acid residues potentially able to participate in binding of PaDIR5 and PaDIR6 to lignin were placed in 3D models (Fig. 2D, fig. S14). Several amino acids putatively responsible for binding located at the inner and outer barrel surfaces of both DIRs, however, as they distributed all over the predicted 3D structure, no specific lignin-binding area could be identified. Further work with site-directed mutagenesis is needed to resolve amino acid residues responsible for lignin binding, and effects of the mutated DIRs on lignin polymerization.

### Physiological function of Norway spruce DIRs

The spruce DIRs strongly enhanced synthetic lignin polymerization, but did not have any clear effect on the lignin or pinoresinol linkage structure. The cDNAs were highly identical (99%) with *PDIR5 and PDIR6* of hybrid white spruce that show induction in the bark and xylem of stems after mechanical wounding or weevil feeding (*30*). Wounding induces a fast lignification response, and DIR-enhanced accelerated lignin production would enable rapid sealing of the wound. The spruce DIRs have a broad expression pattern *in planta*, for example, in vegetative shoots, needles, and wood-forming tissues (*47, 48*) (fig. S15), and possibly have other functions than defense only. Future studies with gene modification in Norway spruce will show whether the lignin-binding DIRs contribute to xylem lignification.

## Conclusions

Our data show that Norway spruce DIRs function in lignin polymerization, not by determining the linkage structure but by increasing lignin yields. The enhanced lignin polymerization can be partially due to binding of DIRs to lignin, and partially by boosting of monolignol oxidation by the oxidative enzyme. The finding that spruce DIRs enhance polymerization, not only of CA but also other phenolic compounds, makes them potentially valuable tools for the biocatalytic valorization of abundant side-stream phenolic compounds into higher-value products.

## Acknowledgements

We thank the laboratory personnel at Luke for technical help. The proteomic analyses were performed at the Meilahti Proteomics Unit Core Facility supported by HiLIFE and Biocenter Finland.

## Author contributions

Conceptualization: KP, MHL, EV, KM, AK. Methodology: KP, MHL, SPH, SH, RS, RIK, THT, GW, CX, TP, KM, AK. Investigation: KP, MHL, RW, RS, SK, SPH, EV, XZ, ASB, THT, AK. Visualization: KP, RW, AK. Funding acquisition: AK. Project administration: AK, KM. Supervision: AK, CX, GW, TP, ASB, KM. Writing – original draft: KP, MHL, RW, RS, SK, RIK, KM, AK. Writing – review & editing: TP, KM, AK.

## Data and materials availability

All data are available in the main text or supplementary materials. The nucleotide sequences of the verified coding regions of *PaDIR5* and *PaDIR6* were submitted to NCBI GenBank with accession numbers PZ658178 and PZ658177, respectively. The LC–MS data were uploaded to ProteomeXchange using Mass Spectrometry Interactive Virtual Environment (MassIVE) platform (*49*); https://massive.ucsd.edu/ProteoSAFe/static/massive.jsp). The dataset identifier is PXD086317.

