## Supplemental Materials for "Two lignin-bound dirigent proteins of Norway spruce enhance lignin polymerization"

**Title:**

#### Supplementary Materials

Materials and Methods

Figs. S1 to S15

Tables S2 to S7

References (50-92)

Auxiliary Supplementary Material for this manuscript includes the following:

Table S1 (an excel table with proteomic data).

### Materials and Methods

#### *Materials*

A Norway spruce tissue culture (line A3/85) was maintained as a callus culture on a solid nutrient medium and transferred to liquid medium for extracellular lignin (ECL) production (*19, 20*). Cell suspension cultures were incubated at 20 °C on a platform shaker (100 rpm) in a 16 h light/8 h dark cycle (Osram warm white, 20–50 μmol $m^{-2}$ $s^{-1}$). When ECL was clearly visible in the culture medium (ca. 5–15 d after transfer of cells into liquid cultures), cells were filtered away with a Miracloth and lignin was pelleted by centrifugation. ECL was washed twice with water to remove soluble compounds and lyophilized. Lignin-bound proteins were extracted from ECL collected from three separate culturing experiments with buffered 1 M NaCl and concentrated as described in (*21*).

Laboratory chemicals were purchased from Merck (Germany), Thermo Fisher Scientific (USA) and Avantor/VWR (USA), unless otherwise stated.

#### *Sample preparation for proteomic LC-MS/MS analysis*

Lignin-bound protein fractions of the 3 biological replicates (20 µg equivalent of protein amounts based on BCA kit protein concentration measurements) were taken for in-solution digestion. The protein solutions were concentrated in Amicon Ultra 10 kD cut-off filters and washed once with 300 µL of 100 mM ammonium hydrogen carbonate (ambic). Proteins were reduced and alkylated in a single step using 5 mM Tris(2-carboxyethyl) phosphine hydrochloride and 50 mM iodoacetamide for 30 min at room temperature (approx. 22 °C) in the dark with shaking. The samples were washed twice with 300 µL of 100 mM ambic. Finally, 0.5 µg of trypsin (Promega) was added, followed by addition of 100 µL of 100 mM ambic and overnight incubation at room temperature. The next day, 0.25 µg of trypsin was added and samples were incubated at 37 °C for 4 h with shaking. After digestion, peptide digests were spun and collected. Peptides were desalted using C18 tips (Thermo Scientific, Pierce) according to the manufacturer’s instructions.

#### *LC-MS/MS analysis*

The peptides were resuspended in 80 µL of 0.1% trifluoroacetic acid (TFA), vortexed for 3 min and sonicated for 5 min. For each sample, 4 µL was diluted in 20 µL of 0.1% TFA to be loaded onto Evotips (Evosep Biosystems, Odense, Denmark) according to the manufacturer’s instructions. LC-MS/MS analysis was performed on an Orbitrap Astral mass spectrometer (Thermo Fisher Scientific) coupled to an Evosep Eno (Evosep Biosystems, Odense, Denmark) and controlled by Thermo Scientific Xcalibur software (version 4.7.102.25). The samples were analyzed using 30 sample per day (SPD) gradient method on an Endurance analytical column (15 cm x 150 µm), which was connected online through an EASY-Spray source. The column oven was held at 40 °C. Mobile phase A was 0.1% formic acid in water and mobile phase B was 0.1% formic acid in acetonitrile.

For data-independent acquisition (DIA) in positive mode, MS1 spectra were acquired at a resolution of 240,000 over m/z 380–980. RF lens was set to 40%, the MS AGC target was set to 500%, and the maximum injection time for MS was set to 5 ms. MS/MS spectra were acquired with a 2 Th isolation windows over m/z 150–2000 with a normalized AGC target of 500%, the maximum injection time of 3 ms, and a normalized HCD collision energy of 25%.

Data-dependent acquisition (DDA) was performed in positive mode with a fixed cycle time of 0.6 sec. MS1 spectra were acquired in the Orbitrap at a resolution of 240,000 over m/z 350–1500. The RF lens was set to 40%, the normalized AGC target to 500% and the maximum injection time to 5 ms. MS/MS spectra were acquired with a 1.2 Th isolation window, a normalized HCD collision energy of 30%, a scan range of m/z 150–2000, a normalized AGC target of 50% and a maximum injection time of 10 ms.

##### *Data processing*

DIA (spectral library-based analysis): Raw Orbitrap Astral DIA data were processed using DIA-NN software version 2.7.0 (*50*). Predicted spectral libraries were generated from two *Picea abies* protein databases. The first database was the *P. abies* 1.0 protein database [(ConGenIE) (*47*), now integrated into PlantGenIE, https://www.plantgenie.se (*48*)], released in 2013 with 26,437 protein sequences. The second, and more comprehensive, was the *P. abies* 2.0 genome database (*51*) (181,046 protein sequences), to which the protein sequence of hybrid white spruce (*P. engelmannii x P. glauca*) PDIR6 (ABD52117.1) was added. This sequence is 99.5% identical to the *P. abies* PaDIR6 sequence, and the peptides detected would prove the existence of the corresponding protein in Norway spruce. The following parameters were used: Trypsin/P as the protease with up to 2 missed cleavages; carbamidomethylation of cysteine as a fixed modification, oxidation of methionine, phosphorylation of serine, threonine, and tyrosine (STY) and deamidation of asparagine and glutamine as variable modifications, with maximum of one variable modification per peptide, peptide length 6 to 30 residues; precursor charge from 2 to 5; precursor range from m/z 380 to 980; and fragment ion range from m/z 150 to 2000. For the raw file searches, protein inference was enabled, and proteotypicity was based on protein names from FASTA file. MS1 and MS/MS mass tolerances were set to 10 and 15 ppm, respectively. Match-between-runs was enabled, and "IDs, RT and IM profiling" was selected for library generation. The machine-learning, quantification strategy, and cross-run normalization were set to cross-validated NNs, QuantUMS, and RT-dependent respectively (*52–54*). The false discovery rate for the output filtering was set to <1%. For data analysis the DIA-NN pr_matrix and pg_matrix were utilized (*50, 55*).

DDA (SEQUEST HT search): Raw Orbitrap Astral DDA files were analyzed qualitatively in Proteome Discoverer (PD), version 3.3.1 (Thermo Scientific) (*56*). Proteins were identified with the built-in SEQUEST HT search engine (*57*) against the same *P. abies* 1.0 protein and PDIR6-supplemented *P. abies* 2.0 databases described above. Precursor and fragment mass tolerances were set to 10 ppm and 0.02 Da, respectively. Trypsin was specified as the enzyme, with up to two missed cleavages allowed. Carbamidomethylation of cysteine was set as a fixed modification, and oxidation of methionine, deamidation of asparagine and glutamine, and phosphorylation of serine and threonine were set as variable modifications. The FDR was set to below 1%, and the minimum peptide length was six amino acids.

Protein identifications with at least 1 unique peptide from 2 or more samples or 2 or more unique peptides from a single sample were used for analysis in the protein lists of all samples (table S1). The LC–MS data were uploaded to ProteomeXchange using Mass Spectrometry Interactive Virtual Environment (MassIVE) platform (*49*; https://massive.ucsd.edu/ProteoSAFe/static/massive.jsp). The dataset identifier is PXD086317.

##### *cDNA synthesis*

Total RNA was isolated from lignin-forming cultured spruce cells (ca. 1 g) and developing xylem (ca. 1 g) with a cetyltrimethylammonium bromide (CTAB) -based method optimized for coniferous species (*58*). RNA quality was assessed with Bioanalyzer and RNA nano chip (Agilent, USA), and the concentration measured with Nanodrop One (Thermo Fisher, USA).

Reverse transcription was done with Superscript IV (Thermo Fisher Scientific) according to manufacturer´s protocol.

The Norway spruce genome assembly (v1.0, ConGenIE) (*47*), currently integrated to PlantGenIE, https://www.plantgenie.se) (*48*) and published expression data were utilized as sources of the sequence information for gene-specific primer designing. cDNA (1 µL) was used as a template for PCR reactions for target genes MA_84713g0010 (v1.0 genome, *PaDIR5;* PA_chr05_G000196, v2 genome) and MA_10436984g0050 (v1.0 genome; *PaDIR6*). *PaDIR6* is a *bona fide* Norway spruce gene and is well represented in the raw sequencing data underlying version 2 of the spruce genome assembly. However, it is absent from the released assembly (N. Street, UPSC, pers. comm.). Primers and PCR conditions used for cloning are listed in table S7. Amplicons of the expected size were cut from the agarose gel and extracted with NucleoSpin Gel Clean-Up mini kit (Macherey-Nagel) and cloned to pJET1.2 blunt cloning vector plasmids via CloneJET PCR cloning Kit (Thermo Fisher). Resulting constructs were transformed to chemically competent *Escherichia coli* DH5α cells via heat shock. Cells were plated on Luria Bertani (LB) plates supplemented with 50 µg/mL ampicillin and grown overnight at 37 °C. Resulting colonies were further grown in a suspension (á 5 mL) overnight at 37 °C in shaking (200 rpm). Plasmids were isolated with a NucleoSpin plasmid mini kit (Macherey-Nagel) and eluted to 50 µL of PCR grade water.

Inserts were sequenced with a BigDye 3.1 terminator protocol (Thermo Fisher Scientific, Applied Biosystems) and a 3500XL sequencer (Applied Biosystems). Sequences were analyzed with a Sequencher software (Gene codes corporation, version 5.4.6.), and the verified nucleotide sequences of coding regions of *PaDIR5* and *PaDIR6* were deposited into the National Center for Biotechnology Information database under accession numbers PZ658178 and PZ658177.

Sequence alignments were performed with Clustal Omega (EMBL-EBI) (*59, 60*). Theoretical isoelectric points (pI) and molecular weights (Mw) of DIRs were computed using the ExPASy Compute pI/Mw tool (*61, 62*), the signal sequences predicted using SignalP 6.0 (*63*), PrediSi (*64*) and Phobius (*65*) tools, and N-glycosylations using NetNGlyc 1.0 (*66*) and GlycoEP (*67*) tools.

##### *Expression constructs*

Synthetic genes, pPICZαA expression vectors, cloning and codon optimization service were obtained from GeneScript Biotech (Netherlands). *Escherichia coli* strain TOP10 [$F^-$mcrA, Δ(*mrr-hsd*RMS-*mcr*BC), ϕ80*lac*ZΔM15, Δ*lac*X74, *rec*A1, *ara*D139, Δ(*ara-leu*)7697, *gal*U, *gal*K, *rps*L($Str^R$), *end*A1, *nup*G] and *Pichia pastoris* strain X-33 (wild-type, $Mut^+$), and restriction enzymes were from Thermo Fisher Scientific (USA).

The open reading frames (ORF) of *PaDIR5* and *PaDIR6* were purchased as synthetic genes subcloned into pPICZαA plasmid within the *Pml*I and *Kpn*I restriction sites, under the control of the *alcohol oxidase I* (*AOX1*) promoter and terminator, and in frame with a secretion signal peptide of a *Saccharomyces cerevisiae* α-mating factor. The ORFs were codon-optimized for *P. pastoris* and cloned without the N-terminal secretion signal sequences and stop codons allowing the addition of a vector-encoded C-terminal $(His)_6$-tag and Myc-tag sequences for protein purification.

The synthetic-gene-harboring plasmids were propagated in *E. coli* TOP10 cells, which had been made chemically competent with a calcium chloride treatment (*68, 69*). After transformation with the heat shock method at 42 °C, the transformants were selected on low salt LB-agar (1% tryptone, 0.5% yeast extract, 0.5% NaCl, 2% agar) containing 25 μg/mL zeocin (InvivoGen, USA). After verification that the insert sequences were in a correct frame (in Macrogen Europe), the vectors were linearized with *Mss*I and transformed by electroporation (GenePulser Xcell, Bio-Rad, USA) into *P. pastoris* X-33 cells, which had been made competent by a method of Lin-Cereghino et al. (*70*). The transformants were selected on YPDS agar (1% yeast extract, 2% peptone, 2% dextrose, 1 M sorbitol, 2% agar) supplemented with 100 μg/mL zeocin.

##### *Transformant selection*

The most productive clones were selected by a colony blot. Maximum 25 colonies / plate were incubated on BMMY agar (buffered methanol-complex medium for yeast containing 1% yeast extract, 2% peptone, 100 mM K-phosphate buffer, pH 6, 1.34% yeast nitrogen base with ammonium sulfate without amino acids, 4 x $10^{-5}$% biotin, 0.5% methanol, 100 μg/mL zeocin, 2% agar) under nitrocellulose membrane (Amersham Protran Premium 0.45 NC Western blotting membrane, Cytiva, USA), at 30 °C for 3 days. The colonies were fed by adding 50 μL methanol onto the lid every 24 h.

A polyclonal His-tag rabbit antibody (2365S, Cell SignalingTechnology, USA) was used as a primary antibody (1:1 000 dilution) in a Tris-buffered saline (20 mM Tris base pH 7.6, 150 mM

NaCl, 0.1% Tween 20) containing 5% bovine serum albumin (BSA) (Fisher BioReagents, USA), and a goat anti-rabbit IgG horseradish peroxidase conjugate (A16096, Invitrogen, Thermo Fisher Scientific, USA) was used as a secondary antibody (1:10 000 dilution) in a Tris-buffered saline containing 5% nonfat milk powder. The blots were visualized by enhanced chemiluminescence (Amersham ECL Prime Western Blotting Detection Reagent, Cytiva, USA) and exposure to X-ray film (Amersham Hyperfilm ECL, Cytiva, USA). The best secreting colonies with the largest areas detected on the membrane were inoculated onto YPD (1% yeast extract, 2% peptone, 2% dextrose, 2% agar) plates containing 100 μg/mL zeocin for protein production.

##### *Heterologous protein production in Pichia pastoris*

Prior to protein production in higher volumes (2–4 L), the methods were experimented with volumes of 50–100 mL and the protein products purified with a PrepEase His-tagged Protein Purification Midi Kit (Affymetrix, USA).

For protein production, the colonies of the chosen clones were inoculated into 5 mL of YPD-medium and incubated for 6 h at 30 °C in an orbital shaker (160 rpm). The Erlenmeyer flasks containing 3.6 L of BMGY (buffered glycerol-complex medium for yeast containing 1% yeast extract, 2% peptone, 100 mM K-phosphate buffer, pH 6, 1.34% yeast nitrogen base with ammonium sulfate without amino acids, 4 x $10^{-5}$% biotin and 1% glycerol) were inoculated with the YPD-preculture (150–200 µL / 100 mL BMGY). The cells were grown at 16 °C in an orbital shaker (180 rpm) to an $OD_{600}$ 2–6 and harvested by centrifugation (4 000 × g, 5 min, 20 °C). Protein expression was initiated by resuspending the cells into 800 mL of BMMY medium at 20 °C, and further induced by supplementing the culture with methanol to 3% (v/v) daily for 4 days.

Cells were collected by centrifugation (6 000 × g, 10 min, 4 °C), after which the pH of the culture supernatants was adjusted to 7.4 with 1 M NaOH. The supernatants (800 mL) were filtered with 5 μm and 0.45 μm polyethersulfone (PES) filters (Sterlitech Corporation and Thermo Fisher Scientific, USA, respectively) and concentrated to 100 mL with a crossflow cassette with a PES membrane (molecular weight cutoff of 10 kDa; Sartorius, Germany).

##### *Protein purification and quantification*

The concentrated culture medium was loaded at a flow rate of 1 mL/min in 5 mL HisTrap HP columns equilibrated by five column volumes of the binding buffer (20 mM Na-phosphate buffer, pH 7.4, 500 mM NaCl, 30 mM imidazole) (Cytiva, USA). The columns were connected to an Äkta Go protein purification system controlled by a Unicorn software (Cytiva, USA). The unbound proteins were washed with ten column volumes of the same buffer at the flow rate of 5 mL/min. The bound proteins were eluted with a linear gradient of ten column volumes of elution buffer (20 mM Na-phosphate buffer, pH 7.4, 500 mM NaCl, 500 mM imidazole). Eluted 2-mL fractions that contained DIRs were pooled. The fractions were concentrated and buffer-exchanged into 20 mM Na-acetate, pH 5.0, supplemented with 1 mM $CaCl_2$ using Macrosep centrifugal device with Omega membranes (molecular weight cutoffs of 3 and 10 kDa, Cytiva, USA). Protein concentrations were determined with a Pierce Coomassie (Bradford) protein assay kit (Thermo Fisher Scientific, USA) according to manufacturer’s instructions using albumin as a standard.

##### *Gel electrophoresis, western blot and deglycosylation analyses*

Purity of DIRs was assessed by sodium dodecyl sulfate polyacrylamide gel electrophoresis (SDS-PAGE) and western blot analyses. SDS-PAGE gels were run in a vertical Mini protean tetra cell system (Bio-Rad, USA) using precast Any kD Mini-PROTEAN TGX or Mini-PROTEAN TGX Stain-Free (Bio-Rad, USA) gels and a discontinuous buffer system described by Laemmli (*71*). The protein ladders used were Precision Plus protein Unstained Standards (Bio-Rad, USA) and EZ-Run Prestained *Rec* Protein Ladder (Fisher BioReagents, USA). Protein samples for SDS-PAGE were mixed with a reducing sample buffer (Thermo Fisher Scientific, USA) in a ratio of 1:5 and boiled in a heat block at 95–100 °C for 10 min. Gels were stained with PageBlue protein staining solution (Thermo Fisher Scientific, USA) according to manufacturer’s instructions, or visualized with ChemiDoc MP imager and ImageLab 6.1 software (Bio-Rad, USA).

For western blot analyses, the proteins were transferred onto nitrocellulose membranes with a Trans-Blot Turbo Transfer System (Bio-Rad, USA). The blotting was performed similarly to the colony blot described earlier. The bands of both DIRs were also cut out from the SDS-PAGE gels, and the proteins verified by tandem mass spectrophotometry (MALDI-TOF-TOF) at the Meilahti Proteomics Unit, University of Helsinki, Finland.

To investigate possible glycosylation, spruce DIRs were treated with PNGase F deglycosylation enzyme (New England Biolabs) using protocols for denaturing and non-denaturating reaction conditions according to the manufacturer´s instructions. After the enzymatic treatment, the possible mobility shifts of the proteins were detected on SDS-PAGE gels, analytical SEC and western blot membranes.

To investigate how spruce DIRs enhance lignin polymerization even after boiling, they were analyzed in native PAGE with native sample buffer (Bio-Rad, USA) mixed in a ratio of 1:1 without and with boiling for 10 min. The DIRs were visualized by stain-free technologies (see above), by silver staining (*72*) and by western blot. Also analytical SEC was conducted (see below).

##### *Analytical size exclusion chromatography*

To analyze the molecular weight of the DIRs, size exclusion chromatography (SEC) was used. Samples were injected into the Äkta Pure 25M (Cytiva, USA) chromatography system equipped with Superdex™ 200 10/300 (GE Healthcare) gel filtration column. Proteins were separated with an isocratic flow of 0.5 mL/min of 20 mM Na-acetate buffer (pH 5.0) supplemented with 1 mM $CaCl_2$. Proteins were detected with UV-VIS detector at 280 nm. Protein standards (bovine γ-globulin, 150 kDa; lactotransferrin, 80 kDa; BSA, 66.5 kDa; α-lactalbumin, 14.2 kDa) were run separately to estimate the molecular weight of the eluting samples. Void volume ($V_0$) and included volume ($V_i$) were determined by using exovesicles (*73*) and B12 vitamin (1.36 kDa) as markers, respectively.

##### *Per(oxidase) activity assays*

To investigate coniferyl alcohol (CA) (per)oxidase activity levels in enzyme preparations used for synthetic lignin production, enzyme activities were measured in triplicates as described in (*20*). CA peroxidase activity was determined at 262 nm with 100 μM CA and 250 μM $H_2O_2$ in 45 mM Na-acetate buffer, pH 5.0, supplemented with 2.5 mM $CaCl_2$. For laccase (LAC), CA oxidase activity was measured at 262 nm using 75 μM CA in 45 mM Na-acetate buffer, pH 5.0. Assays were carried out in a volume of 100 μL at 22 °C with a UV-VIS spectrophotometer (Shimadzu UV-1900i, Japan). Ɛ of 14 000 $M^{-1}$ $cm^{-1}$ for CA was used for quantitative calculations (*74*).

To assay the effect of spruce DIRs on LAC and HRP activity, CA (per)oxidase activity was measured in a quartz cuvette in a volume of 1000 µL with 100 µM CA and increasing amount of DIR (0–10.5 nmol). In assays with HRP, the reaction was supplemented with 2.5 mM $CaCl_2$, and initiated by the addition of 250 µM $H_2O_2$. The initial, linear decrease in A262 was recorded.

##### *Synthetic lignin production from coniferyl alcohol in vitro*

Synthetic lignins (DHPs) were produced by using horseradish peroxidase (HRP) and a fungal LAC as enzymes according to (*21*). HRP type II was purchased from Merck (Germany), and *Trametes hirsuta* LAC, produced and purified as described previously (*75*), was obtained from the VTT enzyme collection. A stock solution of CA (34 mM) was prepared by dissolving 153.2 mg CA (98%, Apollo Scientific) in ca. 1 mL of acetone, followed by addition of 24 mL water. In endwise synthesis, 20 mL total volume of DIR (final concentration 1.5 nmol/mL) together with HRP containing 800 nkat CA peroxidase activity (13.3 nkat/mL in the final volume) in 50 mM Na-acetate buffer, pH 5.0, was placed in an Erlenmeyer flask. The solution was fed with 20 mL 34 mM CA in water and 20 mL 34 mM $H_2O_2$ in water under continuous stirring (700 rpm) to a final concentration of 11.3 mM (both). Feeding was performed at a flow rate of 1 mL/h for 20 h at 22 °C in the dark using one or two micro pumps (Syringe pump ‘22’, Harvard Apparatus, USA; Legato 200 with 6/10 multirack, KD Scientific, USA). The reaction was allowed to continue for additional 4 h. DHP was also produced with LAC containing the same amount of CA oxidase activity as HRP, and $H_2O_2$ was replaced with water. In controls, DIR was replaced with a corresponding volume of buffer (20 mM Na-acetate, pH 5.0, supplemented with 1 mM $CaCl_2$). Additional control was prepared with BSA (final concentration 1.5 nmol/mL) instead of DIR. The DHPs were pelleted by centrifugation (2 987 x g, in a swing-out rotor, 45 min, 4 °C), washed three times with ultrapure water, freeze-dried and weighed. The supernatants of the DHP production mixtures were frozen for the analyses of low-molecular-weight compounds.

To investigate whether DIRs affect the speed of DHP formation, synthetic lignin samples with or without DIR/BSA addition were produced using a bulk method with all reagents added to the reaction flask in a single batch in the beginning (*76*) in a final volume of 5 mL, and photographed every 30 min up to 10 h, and once more after 24 h.

Experiments showed that the LAC activity used in the first DHP production experiments (13.3 nkat/mL) consumed all CA substrate (>90%) already in the first four hours of the experiment. For this reason, the LAC dosage used in the following DHP production experiments was reduced to 0.053 nkat/mL. With this activity level, the CA concentration did not start limiting the DIR-enhanced polymerization reaction during the 24-h DHP production reaction (data not shown). Four endwise syntheses of DHPs (15 mL total volume) were performed with LAC (0.053 nkat/mL) as described earlier with some reactions supplemented with boiled (100 °C, 10 min) DIRs/BSA. After freezing and thawing, some after-precipitation/pelleting was observed in some supernatants that had been separated from the DHP pellets. These precipitates were pelleted by centrifugation and weighed. There was no need, however, to dilute HRP, since CA, the substrate, was still abundantly present after the 24-h polymerization reaction in the soluble part of the reaction mixture supplemented with HRP, $H_2O_2$ and DIR (fig. S7; table S3).

Statistical significance of the differences in the DHP yields was assessed after logit transformation by one-way ANOVA followed by Dunnett’s post hoc test to compare each treatment with the control.

##### *DHP production from p-coumaryl and sinapyl alcohols*

To investigate whether spruce DIRs affect polymerization of other canonical monolignols, DHPs were produced first with the bulk method and then with the endwise method using *p*-coumaryl (*p*-CA) and sinapyl alcohol (SA) as substrates using LAC (0.053 nkat/mL) as an oxidative enzyme. Stock solutions (34 mM) of *p*CA (99.63%, TargetMol) and SA (>95%, Cayman Chemicals) were prepared by dissolving the compounds in a few drops of acetone prior to adding water. In the bulk synthesis, *p*-CA and SA were tested in a volume of 1 mL in 10 mL glass tubes and the reagent concentrations were similar to ones used in production of DHPs from CA. Tubes were incubated for 20 h in shaking (150 rpm) at 21 °C. Reactions were terminated by boiling the suspensions in 2-ml tubes at 100 °C in a heat block. In the endwise synthesis, the substrate, LAC and DIR concentrations were similar to the ones used in DHP production from CA in a total reaction volume of 15 mL. Since no polymer was formed with SA as a sole substrate, DHP production was performed according to the method of Tobimatsu et al. (*77*) with slight modifications. CA was added as a co-substrate in a ratio of SA:CA 9:1 and the pH of Na-acetate buffer was lowered to 3.5.

##### *Analysis of the low-molecular-weight compounds*

Low-molecular-weight phenolic compounds from the liquid phase of the DHP production reactions were determined by GC–MS. Before identification, the phenolic compounds were extracted from the solution with ethyl acetate (EtOAc) for 5 times. The EtOAc phases were collected, combined, evaporated, and dried. The white crystalline solid was used for the subsequent analysis.

Extracted compounds were separated by silica packed into a glass column using hexane: methyl tert-butyl ether (MTBE) (1:4, v/v) as an eluent. Structures of separated compounds were identified by a combination of GC–MS and NMR. For GC–MS, ~1 mg sample was silylated with 1 mL pyridine/*N,O*-bis(trimethylsilyl)trifluoroacetamide (BSTFA) / trimethylchlorosilane (TMCS) (1:4:1, v/v/v) at 70 °C for 45 min. After silylation, the mixture was injected into GC-MS with an HP 6890 GC (Hewlett-Packard, USA) and a HP 5973 quadrupole mass selective detector (EI, 70 eV) using an HP-1 capillary column (25 m x 0.2 mm i.d., 0.11 μm film thickness). Helium was used as carrier gas at a flow rate of 0.8 mL/min and a split flow rate of 15 mL/min. The initial temperature of the column was 80 °C and increased to 300 °C at a rate of 8 °C/min. For the NMR analysis, the TLC-purified sample was dissolved in 0.6 mL DMSO-$d_6$. The mixture was transferred into a 5 mm NMR tube. The 2D $^{1}H$-$^{13}C$ HSQC NMR experiment was performed on a Bruker AVANCE III 500 MHz spectrometer (Bruker Ltd., Switzerland) equipped with a 5 mm Z-gradient broadband observe cryoprobe.

In order to investigate whether the spruce DIRs affect stereoselectivity of CA coupling, the enantiomers of pinoresinol isolated from the DHP production reactions with HRP as an oxidative enzyme were identified according to Smeds et al. (*78*). For the analysis, pinoresinol was separated and purified by TLC. The purified compound was dissolved in methanol and injected into HPLC system (Agilent 1260 Infinity, USA) equipped with a UV detector using a chiral column (Chirobiotic V; Supelco Analytical, Bellefonte, CA, USA), of 2.1×250 mm dimensions and particle size of 5 μm, equipped with a Symmetry C18 guard column (2.1×10 mm, 3.5 μm). MeOH/ultrapure water (0.1% AcOH) (35:65, v/v) was used as the eluent at the flow rate of 0.2 mL/min. The signals at 190 nm were recorded. The pure (+)-pinoresinol (Sigma-Aldrich) and the mixture of (+)- and (–)-pinoresinol were used as standards.

##### *NMR*

DHPs, Norway spruce ECL and milled wood lignin (MWL) were acetylated before NMR analyses. MWL was prepared as described by Obst and Kirk (*79*) (kindly donated by Dr. A.

Pranovich, Åbo Akademi University, Finland) and ECL produced as described previously (*20*). The lignin samples (13–121 mg) were suspended into 10 mL mixture of pyridine and acetic anhydride (1:1, v/v) and stirred for 1–3 days at 20 °C. Successive addition of 4 x 15 mL ethanol, 3 x 15 mL toluene and 2 x 15 mL chloroform, respectively, to the samples and evaporation of the solvents in a rotavapor was performed until all residual solvents were removed from the samples. Finally, the samples were vacuum-dried at 40 °C overnight.

The lignin interunit linkages of acetylated lignins were quantified using the 2D $^{1}H$-$^{13}C$ $HSQC_0$ NMR method (*80*). Acetylated samples (~110 mg) were dissolved in DMSO-$d_6$ (0.7 mL, Eurisotop, Saint-Aubin, France). Three phase sensitive, gradient selected constant-time 2D $^{1}H$-$^{13}C$ HSQCi (i=1,2,3) experiments were acquired for each sample to construct $HSQC_0$ data as described previously (*81, 82*). The experiments were performed at 27 °C on Bruker Avance III 600 or Bruker Avance III 850 spectrometers (600 and 850 MHz $^{1}H$ frequencies, 850 MHz spectrometer was equipped with a cryoprobe). Echo-antiecho acquisition technique was used to collect phase sensitive 2D data (*83*, *84*). The spectral widths in $^{1}H$- and $^{13}C$-dimensions were 7174/10204 Hz (12 ppm) and 18775/26731 Hz (125 ppm) for 600/850 MHz data, respectively. The carrier positions were 5.0 ppm for $^{1}H$ and 125.0 ppm for $^{13}C$. The 90° pulse widths for $^{1}H$ were 9.47/8.41 ms and for $^{13}C$ 11.30/12.00 ms on 600/850 MHz instruments. Relaxation delay was 10 s, constant-time duration was 10.6 ms and INEPT-delays were optimized for $^{1}J_{CH}$-coupling constant value of 145 Hz. The experiments were acquired utilizing 32/32 dummy scans, 8/16 transients and data matrix size of 850/1024 ($^{1}H$, complex points) × 64/64 ($^{13}C$, complex points) corresponding to FID-acquisition time of 118.49/100.35 ms and the duration of the last $t_1$-increment ($t_{1max}$) of 3.41/2.39 ms for 600/850 MHz data. Instead of 180° rectangular $^{13}C$ pulses, 500 ms adiabatic wideband $^{13}C$ inversion pulses were applied within INEPT-elements. The applied wideband inversion pulse shape was 20% smoothed CHIRP (*85*) with 60/80 kHz bandwidth, frequency sweep from low to high field and 9.77/11.28 kHz RF-power for experiments performed on 600/850 MHz spectrometers. The $^{13}C$-decoupling during the acquisition was accomplished using bilevel adiabatic decoupling scheme with M4P5 supercycle (*86–88*) and 20% smoothed CHIRP pulses (*85*) applied at two power levels corresponding to 0.75 and 1.5 ms pulse widths. For experiments on 600 MHz instrument, the frequency sweep width was 42 kHz and the utilized two RF-power values were 9.4 kHz and 4.7 kHz. Corresponding values for experiments on 850 MHz instrument were 48 kHz frequency sweep width and RF-power values 10.0 kHz and 5.0 kHz. All gradient pulses in $HSQC_i$ experiments were smoothed square shaped with 1 ms duration. Eddy current recovery delay was 200 µs. The data were zero filled up to 1024 complex points in $^1H$-dimension (if the number of acquired point was less) and forward-linear-predicted up to 1024 complex points in $^{13}C$-dimension. Squared cosine apodization was applied in $^1H$- and $^{13}C$-dimensions prior to Fourier transformation. The correlation peak volumes $V_i$ from $HSQC_i$ data were determined by manual 2D integration, and the $ln(V_i)$ values were plotted as a function of $i$. The time-zero volume $V_0$ corresponding to $HSQC_0$ was obtained from the vertical axis crossing of the calculated linear regression line for $ln(V_i)$ vs $i$-data, as discussed by Hu et al. (*82*). All NMR data were acquired and processed using Topspin 4.2.0-software. Microsoft Excel for Microsoft 365 MSO (Version 2308 Build 16.0.16731.20542) software was used to calculate quantitative $HSQC_0$ correlation peak volumes from 2D $HSQC_i$ integral data. For estimation of quantitative $HSQC_0$ correlation peak volumes, all three $HSQC_i$ datasets were utilized.

##### *Size exclusion chromatography (SEC)*

To investigate the molecular weights of DHPs produced, size exclusion analysis (SEC) was conducted. Analyses were conducted in different laboratories having following methods.

Method 1. To investigate the molecular weights of DHPs analyzed with 2D NMR, SEC was conducted as follows: Acetylated lignins were dissolved in tetrahydrofuran (THF). All DHPs produced with HRP, and those produced with LAC without additional protein supplementation dissolved fully. DHPs produced with LAC supplemented with DIR/BSA, however, were not fully soluble but had some precipitate. Since incubation for 48 h at 60 °C did not result in clear solutions, the insoluble material was removed by centrifugation (9 391 x g, 5 min), and a portion of the supernatant was used for the sample preparation. The samples were filtered through hydrophilic 0.22 µm syringe filters (Clarify-PTFE 13 mm) before injection. For SEC, a system consisting of Waters 515 HPLC pump, Biotech DEGASi GPC Degasser, Waters 717 plus Autosampler, Waters 2487 Dual λ Absorbance Detector and Waters 2410 Differential Refractometer together with Waters Styragel HR 2, HR 4 and HR5E, 7.8 x 300 mm columns and a guard column was used. The column oven was thermostated at 30 °C and the flow rate was 0.8 mL/min.

Method 2. The molecular weights of DHPs was determined by an HPSEC system equipped with a differential refractive index (RI) concentration detector and a multi-angle light scattering detector (MALS) using DMSO/LiBr (0.05 M) as an eluent. DHPs (ca. 5 mg) were fully dissolved in 1 mL DMSO/LiBr overnight and filtered through a 0.45 µm Nylon syringe filter.

The column was a Jordi X-stream H2O 103Å (10 × 250 mm, I.D. × L). The column oven was thermostated at 60 °C and the flow rate was 0.8 mL/min. Molecular weight determination was conducted using dextran standards to establish a calibration curve.

Method 3. The SEC method was adapted from Jääskeläinen et al. (*89*). DHP was dissolved in 0.1 M NaOH and filtered (filter pore size 0.45 μm). The SEC measurements were carried out in 0.1 M NaOH eluent (pH 13, 0.5 mL/min, at 25 °C) with PSS MCX 1000 and 100,000 Å columns with a pre-column. The elution curves were monitored with Waters 2998 Photodiode Array detector at 280 nm. The molar mass distributions (MMD) of DHPs were calculated against polystyrene sulphonate (10×PSS, 1600–267,200 g/mol) standards (Polymer Standards Service, Germany), using Waters Empower 3 software.

##### *Isolation of birch bark lignin*

Silver birch (*Betula pendula*) bark was sourced from a plywood mill in Southern Finland. The material was dried at 60 °C for two days and subsequently size-reduced using a Weima WL2 shredder (WEIMA Maschinenbau GmbH, Ilsfeld, Germany) equipped with a 10 mm sieve. The shredded bark was separated into fractions with a Sweco round separator (SWECO, Florence, KY, USA) using 1.8 mm and 0.4 mm screens. The inner bark fraction retained between these meshes (0.4–1.8 mm) was collected and used for tannin and lignin extraction.

The extractions were carried out in two stages. First, tannins were extracted from the inner bark fraction with water at 90 °C for 60 min, using a liquid-to-solid ratio of 10 mL/g. After aqueous extraction, the bark residue was recovered and its dry matter content determined. The material then underwent an alkaline extraction at 150 °C for 60 min. Sodium hydroxide was added at 20% of the bark’s dry mass, i.e., 120 g dry weight of the extracted bark received 24 g of NaOH, and the same liquid-to-solid ratio of 10 mL/g was applied. The alkaline extract was collected and acidified to pH 3 using 2 M hydrochloric acid. The precipitated lignin was separated by centrifugation and the solid fraction was washed with water and freeze-dried.

##### *Binding analyses*

Binding of the spruce DIRs to DHPs during 24-h polymerization was analyzed by SDS-PAGE according to (*26*). Freeze-dried DHPs made from CA and *p*-CA were resuspended in 20 mM Na-acetate, pH 5. An aliquot of each DHP was mixed with the reducing sample buffer, boiled for 10 min at 100 °C and run in SDS-PAGE gels. The method detached proteins bound to lignin and they migrated in the gel based on their molecular weight. The proteins were stained with PageBlue.

Six polymeric substrates [birch inner bark lignin (unground, or ground with mortar and pestle)], kraft lignin, spruce lignin enzymatic hydrolysis residue, wheat straw lignin from soda pulping, microcrystalline cellulose, and xylan from oat spelts) were incubated in 50 mM Na-acetate buffer, pH 5, in a rotating mixer in two replicates for 1.5–2 h or overnight. Several substrate concentrations (10–50 mg/mL) were tested in a total sample volume of 10 mL. After incubation, substrate suspensions were transferred into beakers with magnetic stirring. Substrate suspension (75 µL) from stirring was transferred into a 1.5 mL tube and supplemented with either 75 µL 50 mM Na-acetate buffer, pH 5, or 75 µL PaDIR6 (1.36 nmol) in Na-acetate buffer, while the control samples contained 75 µL buffer and 75 µL PaDIR6 but no polymers. Samples were incubated for 1.5 h with 1 200 rpm at 22 °C. After incubation, the polymers were pelleted by centrifugation (20 800 × g) to remove the polymer-bound DIR from the solution. The supernatant samples were mixed with the reducing sample buffer, boiled for 10 min at 100 °C in a heat block and analyzed in SDS-PAGE gels (Criterion TGX stain-free precast gels or Mini-Protean TGX stainless, Bio-Rad). The DIR band intensities on the gels were compared to those in control samples with GelDoc XR/ChemiDoc MP Imager and ImageLab 5.1 software (Bio-Rad). The intensity of the DIR band with the polymer was compared to the DIR band without the polymer, and the decrease in intensity is presented as % of binding.

##### *Structure prediction and visualization*

Protein structure predictions of amino acid sequences of PaDIR5 and PaDIR6 were generated using UCSF AlphaFold2 CoLabFold (*90, 91*). The reliability of the structures was assessed using per-residue predicted local distance difference test (pLDDT) and predicted aligned error (PAE) scores. The protein structures were visualized using UCSF ChimeraX (version 1.11.1 released 2026-01-23) (*92*).

##### *Circular dichroism analysis*

Thermal stability of the spruce DIRs was evaluated using circular dichroism (CD) spectroscopy. The proteins were diluted to 10 mM Na-acetate buffer, pH 5, containing 0.5 mM $CaCl_2$. The PaDIR5 concentration used in the analysis was 4.2 µM and PaDIR6 concentration 6.75 µM. The spectra were recorded with a Chirascan CD spectrometer (Applied Photophysics, UK) using 1 mm pathlength cuvette, and bandwidth of 1 nm from 195–240 nm. The temperature in the measurement was controlled with a TC125 Peltier type controller (Quantum Northwest). First, the CD spectra were measured at 25 °C. Then, the protein samples were heated to 100 °C for 10 min, using Stuart block heater SBH130D, allowed to cool down to 25 °C, and measured again. The spectra were compared and a wavelength of 205 nm was selected for measurement for temperature-induced unfolding. Temperature ramping was done with 1 °C /0.5 min from 25–82.6 °C. The latter temperature was the upper limit of the instrument.

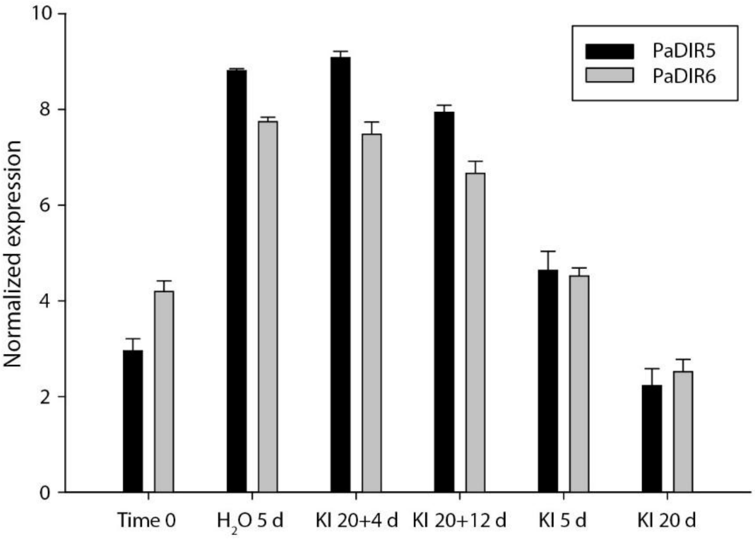

**Fig. S1. Norway spruce *PaDIR5* and *PaDIR6* are induced in cultured Norway spruce cells during extracellular lignin formation**. Normalized expression of *PaDIR5* and *PaDIR6* in tissue-cultured cells of Norway spruce during lignin-forming conditions ($H_2O$ 5 d, KI 20+4 d, KI 20+12 d) and non-lignin-forming conditions (time 0, KI 5 d, KI 20 d). Data retrieved and experimental setup described in (*12*). KI, potassium iodide added to scavenge apoplastic $H_2O_2$ to hinder peroxidase-mediated extracellular lignin formation.

```
                                                                                                                                                                    Sequence identity %
                                                                                                                                                                            with PaDIR6

DIR-b/d    (+)-gossypol          GhDIR6        ------------------------------------------------------------------------------------------------------------------------  0     24.43
DIR-b/d    (+)-gossypol          GhDIR4        ------------------------------------------------------------------------------------------------------------------------  0     21.43
DIR-b/d    (-)-gossypol          GhDIR5        ------------------------------------------------------------------------------------------------------------------------  0     22.02
DIR-b/d    Isoflavene            PsPTS2        ------------------------------------------------------------------------------------------------------------------------  0     24.72
DIR-b/d    Pterocarpan           GePTS1        ------------------------------------------------------------------------------------------------------------------------  0     28.02
DIR-b/d    Pterocarpan           PsPTS1        ------------------------------------------------------------------------------------------------------------------------  0     25.28
DIR-a      (-)-pinoresinol       LuDIR5        ------------------------------------------------------------------------------------------------------------------------  0     45.99
DIR-a      (-)-pinoresinol       LuDIR6        ------------------------------------------------------------------------------------------------------------------------  0     45.50
DIR-a      (-)-pinoresinol       AtDIR5        ------------------------------------------------------------------------------------------------------------------------  0     48.90
DIR-a      (-)-pinoresinol       AtDIR6        ------------------------------------------------------------------------------------------------------------------------  0     47.06
DIR-a      (+)-pinoresinol       FiDIR1        ------------------------------------------------------------------------------------------------------------------------  0     61.29
DIR-a      (+)-pinoresinol       ScDIR1        ------------------------------------------------------------------------------------------------------------------------  0     59.79
DIR-a      (+)-pinoresinol       PsDRR206      ------------------------------------------------------------------------------------------------------------------------  0     59.24
DIR-a      (+)-pinoresinol       LuDIR1        ------------------------------------------------------------------------------------------------------------------------  0     60.75
DIR-a      (+)-pinoresinol       TpDIR5        ------------------------------------------------------------------------------------------------------------------------  0     79.47
DIR-a      (+)-pinoresinol       TpDIR8        ------------------------------------------------------------------------------------------------------------------------  0     80.73
                                 PaDIR5        ------------------------------------------------------------------------------------------------------------------------  0     83.59
                                 PaDIR6        ------------------------------------------------------------------------------------------------------------------------  0     100.0
DIR-e      Casparian strip       AtDIR16       ------------------------------------------------------------------------------------------------------------------------  0     28.96
DIR-e      Casparian strip       AtDIR18       ------------------------------------------------------------------------------------------------------------------------  0     30.56
DIR-e      Casparian strip       AtDIR9        MAKALHITIFLFLISSNLLAFINSARLLDEIQPQPQLVPTGQ----IPTV--------------------------------------------------APTEAE--------------  52    25.39
DIR-e      Casparian strip       AtDIR24       MAKALSLTIFLFLLIA---SNVQSARLLDEVQTQPQLVPQVP----E-------------------------------------------------------------------------  40    27.66
DIR-e      Casparian strip       AtDIR10       ---MAGQKILSLLVIALVVTFAAAARLLDEENAFSATTTTLGSGSGSTGIGFGAGTGSSGSGSTGFGFGAGSGSSGSGSTGSGLGAGTGSIPSSGSGPGLLPTASSVPGSLAGGGSGSLP  117   27.60
DIR-e      Casparian strip       AtDIR25       ---MAGCKVLFFLILALAITFVSAARLLDEEEDIGLVPLPTTSPGPLPTVGLGPFPTANSGPATGIASGTGSASGGLGSLG----TNTGPGPLSTTGSSLLPVASSG--TLPVTGPGPLP  111   26.29

                                                                                                                                                                   β1
                                                                                                                                                                  -----
DIR-b/d    (+)-gossypol          GhDIR6        -------------------------------------------------------------------------MRGTLMLAWILIICLFQVAVQSQRQYYSETRPYI--PRPIKVTKLHF  45
DIR-b/d    (+)-gossypol          GhDIR4        -------------------------------------------------------------------------MRGTSVLSWILILCVCQAAVR--SQYYSDTLPYQ--PRPVLVTNLHF  43
DIR-b/d    (-)-gossypol          GhDIR5        -------------------------------------------------------------------------MRGTWMLSWILIICLSQVAVQ--SQYYSKSRPYH--PRPAKVTNLHF  43
DIR-b/d    Isoflavene            PsPTS2        -------------------------------------------------------------------------MSNSKTFLSLTFFTTFLFFSFVNATYYQDISPSFLGFKQEKLTHIHF  47
DIR-b/d    Pterocarpan           GePTS1        -------------------------------------------------------------------------MAKSTTF-FISLTLPFLLLSVVTATYYQSMSPTVLGFQEEKFTHLHF  46
DIR-b/d    Pterocarpan           PsPTS1        -------------------------------------------------------------------------MAKSSSF-FITFFISLISF-ATATKYYQSLSPTMLGFQEEKFTHLHF  45
DIR-a      (-)-pinoresinol       LuDIR5        -------------------------------------------------------MKHSSSHSSSCLPFLLTT----TTPIFLLLLSLICPAAA---TWRTPTHHQHGRNPNKPCKQLVL  58
DIR-a      (-)-pinoresinol       LuDIR6        ------------------------------------------------------------MKHTSSFHFLLTT----TTLIFLLLLSLISPGDA---TWRTPSHHLQHAKHPKPCKQLVL  53
DIR-a      (-)-pinoresinol       AtDIR5        ----------------------------------------------------------------------MVGQMKS--FLFLFVFLVLTKTVI---SAR-----KPSKSQPKPCKNFVL  40
DIR-a      (-)-pinoresinol       AtDIR6        ------------------------------------------------------------------MAFLVEKQLFKALFSFFLLVLLFSDTVL---SF------RKTIDQKKPCKHFSF  45
DIR-a      (+)-pinoresinol       FiDIR1        --------------------------------------------------------------------------MVSKTQIVALFLCFLTSTSS---ATYGRK-----PRPRRPCKELVF  38
DIR-a      (+)-pinoresinol       ScDIR1        ---------------------------------------------------------------------MEGRKLIITIPLLLFFIAFF-SVPP---AAFGRKVTLPRKRMPQPCMNLVF  47
DIR-a      (+)-pinoresinol       PsDRR206      ---------------------------------------------------------------------------MGSK-LLVLF----VFV-M---LFALSSAIPNKRKPYKPCKNLVF  36
DIR-a      (+)-pinoresinol       LuDIR1        ------------------------------------------------------------------------MAISRSN-IALFFIFFI---------CLSSANSSAKKKQHTPCKELVL  38
DIR-a      (+)-pinoresinol       TpDIR5        --------------------------------------------------------------------------MKAIRVLHLCFLCLLVSAIL---LKSADCHSWKK-KLPKPCKNLVL  42
DIR-a      (+)-pinoresinol       TpDIR8        ------------------------------------------------------------------------MAIWNGRVLNLCILWLLVSIVL---LNGIDCHSRKK-KLPKPCRNLVL  44
                                 PaDIR5        ---------------------------------------------------------------------MA-MAINSNRFVHLCFLLFVVSTVL---LQTTDGRSWKKRPLRQPCRNLVL  47
                                 PaDIR6        ----------------------------------------------------------------------M-AIKKYNRAVHLCFVWLVVSTAL---LQTSDGHSRKKRSLPQPCRNLVL  46
DIR-e      Casparian strip       AtDIR16       ------------------------------------------------------------------------MMIKQSPFLLLTTILF----------TVAVFV--AALDPAPEDPIFEL  36
DIR-e      Casparian strip       AtDIR18       -------------------------------------------------------------------------MMKQSPFSLLTSIFL----------IAALFTATTALDPAPEDPIFEL  37
DIR-e      Casparian strip       AtDIR9        ----------------------------------------------------------------------EEDGTDDNPGLATTTTTA----------S---AVTVPAGPAEATEPLLEF  89
```

```
DIR-e      Casparian strip       AtDIR24       ----------------------------------------------------------------------EE---DDSPQAV--TTTP----------T---PIPLPGPATGGPEPILEF  72
DIR-e      Casparian strip       AtDIR10       TTGSATGAGAGTGSALGGGPGAGSALGGGAGAGPALGGGAGAGPALGGGAGAGSALGGGGA---GAGPALGGGGAGAGPALG-GGVAG----------S---GSALGGGASAGPDNTLVF  220
DIR-e      Casparian strip       AtDIR25       TSSGL-------------LPG--------ASSGNLPGSGSGPLPTVGSGA------------------AATGLGAGA-------------------------GSVIG---GSVPDNTLVF  164

                                                β1      β1- β1’  β1’                                                                                β1’- β2         β2
                                               ---------- --------------                                                                           --------------------
DIR-b/d    (+)-gossypol          GhDIR6        FMHESMGGTN-ASAVI----VAQSNIT-----------------------SNDN------------------------------------------------------NSSVPFGTLFAV  83
DIR-b/d    (+)-gossypol          GhDIR4        YMHEFTGTT----AVV----LTQANIT-----------------------S--N------------------------------------------------------NSSVPFATLVAV  76
DIR-b/d    (-)-gossypol          GhDIR5        FMHEHTGVT----AVV----VAQANIT-----------------------S--N------------------------------------------------------NSSVPFATLVAV  76
DIR-b/d    Isoflavene            PsPTS2        FLHDIVTGPK-PTMII----ASESPLN------------------------GKS------------------------------------------------------ESPLPFGSIVVL  84
DIR-b/d    Pterocarpan           GePTS1        YFHDVVTGPK-PSMVI----VAE--PN------------------------GKA------------------------------------------------------KNSLPFGTVVAM  81
DIR-b/d    Pterocarpan           PsPTS1        YFHDIVTGPK-PSMVF----VAE--PN------------------------GKV------------------------------------------------------ENALPFGTVVAM  80
DIR-a      (-)-pinoresinol       LuDIR5        YYHDILFHGNGDQGNATSAAAANAT---------------------------------------------------------------------------KLG-------DYKFGMLVVF  96
DIR-a      (-)-pinoresinol       LuDIR6        YYHDILFHGNGDQGNATSAAAANAT---------------------------------------------------------------------------KLG-------DYKFGMLVVF  91
DIR-a      (-)-pinoresinol       AtDIR5        YYHDIMFGVD-DVQNATSAAVTNPP---------------------------------------------------------------------------GLG-------NFKFGKLVIF  77
DIR-a      (-)-pinoresinol       AtDIR6        YFHDILYDGD-NVANATSAAIVSPP---------------------------------------------------------------------------GLG-------NFKFGKFVIF  82
DIR-a      (+)-pinoresinol       FiDIR1        YFHDVLFKGN-NYHNATSAIVGSPQ---------------------------------------------------------------------------WGNKTAMAV-PFNYGDLVVF  81
DIR-a      (+)-pinoresinol       ScDIR1        YFHDILYNGK-NAANATSAIVGSPA---------------------------------------------------------------------------WGNRTILAG-QSNFGDMVVF  90
DIR-a      (+)-pinoresinol       PsDRR206      YFHDILYNGK-NAANATSAIVAAPE---------------------------------------------------------------------------GVSLTKLAP-QSHFGNIIVF  79
DIR-a      (+)-pinoresinol       LuDIR1        FFHDIIYNGH-NKANATAAIVAAPE---------------------------------------------------------------------------GVSLTKLAP-QSHFGNIIVF  79
DIR-a      (+)-pinoresinol       TpDIR5        YFHDIIYNGK-NAENATSALVAAPE---------------------------------------------------------------------------GANRTILAG-EFHFGNIAVF  81
DIR-a      (+)-pinoresinol       TpDIR8        YFHDIIYNGK-NAGNATSTLVAAPQ---------------------------------------------------------------------------GANLTIMTG-NYHFGDLAVF  87
                                 PaDIR5        YFHDVLYNGK-NAGNATSTLVGAPQ---------------------------------------------------------------------------GANLTLLSGKDNQFGDLAVF  91
                                 PaDIR6        YFHDVIYNGK-NADNATSTLVGAPQ---------------------------------------------------------------------------GGNLTLLAGKDNHFGDLAVF  90
DIR-e      Casparian strip       AtDIR16       YMHDLLGGSS-PTARPITGLLGN-IYNGQVPFAKQIGFT-PPENGIAIPNANGALPTVNGINGVPLGTGLSGTAYSGQ--N----------LNG------IQTQLGPDGLSLGFGTITVI  135
DIR-e      Casparian strip       AtDIR18       YMHDILGGSS-PTARPITGLLGN-IYNGQVPFAKQIGFV-PPQNGVAIPNANGAMPTVNGINGIPLGTGLSGTAFSGQ--N----------LNG------IQTQLGPDGLSLGFGTITVI  136
DIR-e      Casparian strip       AtDIR9        FMHDVLGGSH-PSARVVTGIVAQTEVNG-IPFSKASNSIFPVDNGVPLVNSNNINS-VINPNTAPLLTGLGGAQTSTVIQNTNGNSNDALSANSLPFVTAGNLPPGAALQHLMFGTITVV  206
DIR-e      Casparian strip       AtDIR24       FMHDVLGGSH-PSARVVTGIVAQTEVNG-IPFSKSSNNIFPVDNAVPLVNANSINN-LINPNTAPLLTGLSGSQANTVIQNSNGNSQGSLSSNNLPFVTTGQLPPIAALQQLMFGSITVV  189
DIR-e      Casparian strip       AtDIR10       FMHDILGGSN-PTARAVTGVVANPALSGQLPFAKPNGANLPVSNGVPSNN--NNNG-IVNNNNVPFLVGLGGTTANILQNNNNGNN----ILNGFPVASGGQLPSGSALQMLMFGTMTVI  332
DIR-e      Casparian strip       AtDIR25       FMHDILGGSN-PTARAVTGVVANAALSGQIPFAKPNGANLPVSNGVPSDN--NNNG-ILNNNNVPLLVGLGGTTSNILQN--NGNN----MLNGLPVANGGQLPSGSSLQMLMFGTLTVM  274

                                                β2   Ω-loop      β3       β3- β4      β4       β4- β5    β5     β5- β6   β6      β6- β7 β7a    β7b           β7- β8 β8
                                               -----------------------------   -------------     ----- ------------ ----------------------------       -       --------
DIR-b/d    (+)-gossypol          GhDIR6        DDPLRIGPEPDSEVIGNAQGLSLLAGINP---RTSTTYFDFGFAT-----GKYNGSSISMFSRTD------LELAVVGGRGRFRMATGFALLNPYLI-------------SGTTVIIEFN  176
DIR-b/d    (+)-gossypol          GhDIR4        NDPLRTGPEPDSELIGNVQGISLLAGSNA----SSTQYIEFGFNT-----GKFNGSSLSVFSRGD------PGLAVVGGRGQFAMATGTALFNPILI-------------NATNVIMEFN  168
DIR-b/d    (-)-gossypol          GhDIR5        NDPLRTGPEPDSEVIGNVQGIALMAGMNA----SSTQYIDFAFNT-----GKFNGSSLSVFSRGE------PGLAVVGGRGRFMMATGVALFNPILI-------------NATTVIIELN  168
DIR-b/d    Isoflavene            PsPTS2        EDPLTVGPELNSELIGKAQGFYVTVSQAAVLELELVMGMTFVFTG-----GKYNGSTLSVLGRNEIIS-PIREMPIIGGTGEFRFARGFLQAKSHAV-------D----YHKGDAHVEYN  187
DIR-b/d    Pterocarpan           GePTS1        DDPLTVGPESDSKLVGKAQGIYTSISQE---EMGLMMVMTMAFSD-----GEFNGSTLSILARNMIMSEPVREMAIVGGTGAFRFARGYAQAKFYSV-------D----FTKGDAIVEYD  182
DIR-b/d    Pterocarpan           PsPTS1        DDPLTAGPERDSKLVGKAQGIYTSISQE---EMGLMMVMTMAFSD-----GEFNGSTLSILGRNMIMSETIREMAIVGGTGAFRFVRGYAQAKFFSV-------D----FTTGDATVEYD  181
DIR-a      (-)-pinoresinol       LuDIR5        DDPVTKDGHLKSKAVARAQGFYFYDMKST---YNAWFAYTLVFNS-----TEHKG-TINIMGADMMSE-KTRDLSVVGGTGDFFMARGIATFRTDTF-------Q-------GDNYFRLE  192
DIR-a      (-)-pinoresinol       LuDIR6        DDPVTKDGHLKSKAVARAQGFYFYDMKST---YNAWFAYTLVFNS-----TDHKG-TLNIMGADMMSE-ETRDLSVVGGTGDFFMARGIATFRTDTF-------Q-------GDAYFRLE  187
DIR-a      (-)-pinoresinol       AtDIR5        DDPMTIDKNFQSEPVARAQGFYFYDMKND---YNAWFAYTLVFNS-----TQHKG-TLNIMGADLMMV-QSRDLSVVGGTGDFFMSRGIVTFETDTF-------E-------GAKYFRVK  173
DIR-a      (-)-pinoresinol       AtDIR6        DGPITMDKNYLSKPVARAQGFYFYDMKMD---FNSWFSYTLVFNS-----TEHKG-TLNIMGADLMME-PTRDLSVVGGTGDFFMARGIATFVTDLF-------Q-------GAKYFRVK  178
DIR-a      (+)-pinoresinol       FiDIR1        DDPITLDNNLHSPPVGRAQGMYFYDQKNT---YNAWLGFSFLFNS-----TKYVG-TLNFAGADPLLN-KTRDISVIGGTGDFFMARGVATLMTDAF-------E-------GDVYFRLR  177
DIR-a      (+)-pinoresinol       ScDIR1        DDPITLDNNLHSPPVGRAQGFYFYDRKDV---FTAWLGFSFVFNN-----SDYRG-SINFAGADPLLI-KTRDISVIGGTGDFFMARGIATLMTDAF-------E-------GEVYFRLR  186
DIR-a      (+)-pinoresinol       PsDRR206      DDPITLSHSLSSKQVGRAQGFYIYDTKNT---YTSWLSFTFVLNS-----THHQG-TITFAGADPIVA-KTRDISVTGGTGDFFMHRGIATITTDAF-------E-------GEAYFRLG  175
DIR-a      (+)-pinoresinol       LuDIR1        DDPITLDNNLHSPPVGRAQGMYLYDTKNT---FTAWLGFTFSLNS-----TEHQG-TINFMGADPLMN-KTRDVSIVGGTGDFFMHRGVATIMTDSY-------E-------GEVYFRLR  177
DIR-a      (+)-pinoresinol       TpDIR5        DDPITLDNNLHSPPVGRAQGFYFYDMKNT---FSAWLGFTFVLNS-----TDHKG-TITFNGADPILT-KYRDISVVGGTGDFLMARGIATISTDSY-------E-------GEVYFRLR  181
DIR-a      (+)-pinoresinol       TpDIR8        DDPITVDNNLHSPPVGRAQGFYFYDMKNT---FSAWLGFTFVLNS-----TDYKG-TITFGGADPILA-KYRDISVVGGTGDFLMARGIATIDTDAY-------E-------GDVYFRLR  183
                                 PaDIR5        DDPITLDNNFHSPPVGRAQGFYLYDMKNT---FSAWLGFTFVLNS-----TDHKG-TITFGGADPILT-KYRDISVVGGTGDFLMTRGIATVNTDSY-------E-------GDVYFRLR  187
                                 PaDIR6        DDPITVDNNFHSPPVGRAQGFYFYDMKNT---FSSWLGFTFVLNS-----TDYKG-TITFSGADPILT-KHRDISVVGGTGDFLMARGIATISTDAY-------E-------GDVYFRLC  186
```

| | | | | |
|---|---|---|---|---|
| DIR-e | Casparian strip | AtDIR16 | DDILTSGPDLGSQPLGKAQGVYVASSADG---STQMMAFTAMLEG-----GEYND-NLNFYGIYRIGS-AMSHLSVTGGTGRFKNACGFAEVRPLIP-------SGQHEVDGAESLLRII | 238 |
| DIR-e | Casparian strip | AtDIR18 | DDIITSGPDLGSQPLGKAQGVYVASSADG---STQMMAFTAMLEG-----GEYND-NLNFYGIYRIGS-AMSHLSVTGGTGRFKNACGFAEVRPLIP-------AGQHFVDGAEMLLRII | 239 |
| DIR-e | Casparian strip | AtDIR9 | DDELTESHELGSAVIGRAQGFYLASSLDG---TSQTLSLTVLLHGEHDQHDTLDD-AISFFGVHRTAS-HASQIAVIGGTGKFEHAKGYAIVETLHN------QDNQHITDGQDTILHFS | 315 |
| DIR-e | Casparian strip | AtDIR24 | DDELTEGHELGSAIIGRAQGFYLASSLDG---TSQTLSLTVLLHEDHDHHDTLDD-AISFFGVHRTAS-HASHIAVVGGTGRFEHAKGYAVVETLHN------QEDQHVTDGHDTILHFS | 298 |
| DIR-e | Casparian strip | AtDIR10 | DDELTEGHELGSGLLGKAQGYYVASAIDG---TSQTMAFTAMFES-----GGYED-SISFFGVLRTAV-SESHIGVMGGTGKYVNARGFAILKTFTGSSGTQQNQPHQFTDGLETVVECT | 442 |
| DIR-e | Casparian strip | AtDIR25 | DNELTEGHELGSGLLGKAQGFYVASALDG---TSQTMAFTAMFES-----GGYED-SISFFGVHRTAA-SESHLGVMGGTGKYVNARGFAIVKTFTGSSGTQQQQPHQFTDGLETVLECT | 384 |

|  |  |  | **β8**<br>------- |  |
|---|---|---|---|---|
| DIR-b/d | (+)-gossypol | GhDIR6 | VTLFHH----- | 182 |
| DIR-b/d | (+)-gossypol | GhDIR4 | FTVIHY----- | 174 |
| DIR-b/d | (-)-gossypol | GhDIR5 | VTVIHY----- | 174 |
| DIR-b/d | Isoflavene | PsPTS2 | VYVFHY----- | 193 |
| DIR-b/d | Pterocarpan | GePTS1 | IFVFHY----- | 188 |
| DIR-b/d | Pterocarpan | PsPTS1 | IFVFHY----- | 187 |
| DIR-a | (-)-pinoresinol | LuDIR5 | MDIKLYDCYKY | 203 |
| DIR-a | (-)-pinoresinol | LuDIR6 | MDIKLYECY-- | 196 |
| DIR-a | (-)-pinoresinol | AtDIR5 | MDIKLYECY-- | 182 |
| DIR-a | (-)-pinoresinol | AtDIR6 | MDIKLYECY-- | 187 |
| DIR-a | (+)-pinoresinol | FiDIR1 | VDINLYECW-- | 186 |
| DIR-a | (+)-pinoresinol | ScDIR1 | TDIKLYECY-- | 195 |
| DIR-a | (+)-pinoresinol | PsDRR206 | VYIKFFECW-- | 184 |
| DIR-a | (+)-pinoresinol | LuDIR1 | VDMKFYDCW-- | 186 |
| DIR-a | (+)-pinoresinol | TpDIR5 | VNITLYECY-- | 190 |
| DIR-a | (+)-pinoresinol | TpDIR8 | VNITLYECY-- | 192 |
| | | PaDIR5 | VNITLYECY-- | 196 |
| | | PaDIR6 | VNITLYECY-- | 195 |
| DIR-e | Casparian strip | AtDIR16 | VHLKY------ | 243 |
| DIR-e | Casparian strip | AtDIR18 | VHLKY------ | 244 |
| DIR-e | Casparian strip | AtDIR9 | VYLTYKA---- | 322 |
| DIR-e | Casparian strip | AtDIR24 | VYLTYYKA--- | 306 |
| DIR-e | Casparian strip | AtDIR10 | VYLSY------ | 447 |
| DIR-e | Casparian strip | AtDIR25 | VYLSY------ | 389 |

**Fig. S2. Multiple sequence alignment.** Norway spruce (*Picea abies*) PaDIR5 and PaDIR6 sequences were aligned with those of (+)-gossypol-forming DIRs (GhDIR4, GhDIR6) and (–)-gossypol-forming DIR (GhDIR5) of *Gossypium hirsutum,* pterocarpan synthase DIRs of *Glycyrrhiza echinata* (GePTS1) and *Pisum sativum* (PsPTS1), and isoflavene synthase DIR of *Pisum sativum* (PsPTS2) from the DIR-b/d subfamily, (–)-pinoresinol-forming DIRs of *Linum usitatissimum* (LuDIR5, LuDIR6) and *Arabidopsis thaliana* (AtDIR5, AtDIR6), and (+)-pinoresinol-forming DIRs of *Forsythia intermedia* (FiDIR1), *Schizandra chinensis* (ScDIR1), *Linum usitatissimum* (LuDIR1), *Pisum sativum* (PsDRR206) and *Thuja plicata* (TpDIR5, TpDIR8) from the DIR-a subfamily, and six DIRs affecting Casparian strip lignin formation in *A. thaliana* (AtDIR9, -10, -16-, 18, -24, -25) from the DIR-e subfamily. The PaDIR5 and PaDIR6 sequences are indicated by green font, PsDRR206 sequence by red font and predicted signal sequences of all the DIRs by blue font. The secondary structures of PaDIR6 are shown above the sequence alignment, where β-strands are marked with blue, loops between the strands with orange and helices with red color.

Predicted N-glycosylation sites are highlighted in green. The residue numbering of the following information is based on their occurrence in PsDRR206. The six amino acids that are differentially conserved between (+)-pinoresinol- (Gly95, Leu113, Phe115, Phe117, Phe130, Ile/Leu161) and (−)-pinoresinol- (Ala98, Phe116, Tyr118, Leu120, Ile133, Phe164; numbering based on their occurrence in AtDIR6) forming DIRs are highlighted in gray and orange, respectively (*32*). Conserved residues His39, Asp40, Thr84, Ser91 and Arg 141 in all pinoresinol-, pterocarpan-, and isoflavene-forming DIRs and Casparian strip DIRs with the exception of Arg141, are highlighted in berry pink. Other residues lining the interior of the active site pocket in (+)-pinoresinol-forming PsDRR206 (Phe38, Phe79, Asp81, Tyr101, Ser111, Leu113, Phe115, Ile161, Leu174) are highlighted in yellow. Arg159 and Glu185, residues participating in maintaining monomer orientation in the trimer structure of AtDIR6 are shaded in blue. These residues are conserved among other pinoresinol-forming DIRs, and are present also in PaDIR5 and PaDIR6.

GenBank and the Arabidopsis Information Resource database accession numbers are: AtDIR5 (*A. thaliana* dirigent protein 5), At1g64160; AtDIR6 (*A. thaliana* dirigent protein 6), At4g23690; AtDIR9 (*A. thaliana* dirigent protein 9), At2G39430; AtDIR10 (*A. thaliana* dirigent protein 10), AT2G28670; AtDIR16 (*A. thaliana* dirigent protein 16), At3G24020; AtDIR18 (*A. thaliana* dirigent protein 18), At4G13580; AtDIR24 (*A. thaliana* dirigent protein 24), At3G55230; AtDIR25 (*A. thaliana* dirigent protein 25), At1G07730; LuDIR1 (*L. usitatissimum* dirigent protein 1), KM433751; LuDIR5 (*L. usitatissimum* dirigent protein 5), KM433753; LuDIR6 (*L. usitatissimum* dirigent protein 6), KM433752; FiDIR1 (*F. intermedia* dirigent protein 1), AF210061; PsDRR206 (*P. sativum* dirigent protein DRR206), U11716 ; ScDIR (*S. chinensis* dirigent protein), HQ428029; TpDIR5 (*T. plicata* dirigent protein 5), AF210067; TpDIR8 (*T. plicata* dirigent protein 8), AF210070. RCSB Protein Data bank accession codes for GePTS1, PsPTS1 and PsPTS2 are 6OOC, 6OOD and 8TH2, respectively, and UniProt codes for GhDIR4, GhDIR5 and GhDIR6 A0A0U5J596, A0A5D2ZI03 and A0A1U8J731, respectively.

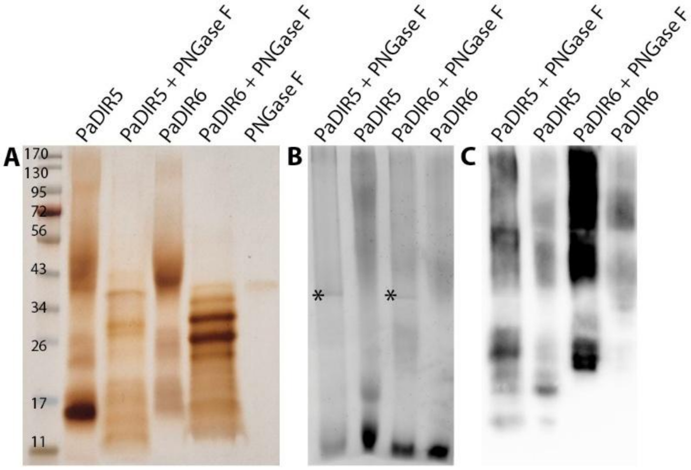

**Fig. S3. Spruce DIRs heterologously produced in *Pichia pastoris* have differently glycosylated isoforms, and form multiple oligomers. (A)** Untreated and deglycosylated PaDIR5 and PaDIR6 (both 10 µg) on silver-stained SDS-PAGE gel. Untreated DIRs have differently glycosylated isoforms as shown by diffuse bands with a smear at 40–45 kDa. Deglycosylated DIRs are composed of two bands of ca. 27 and 29 kDa (PaDIR5) and ca. 26 and 30 kDa (PaDIR6). **(B)** Analysis of spruce DIRs on native PAGE after deglycosylation with PNGase F in non-denaturating conditions, and **(C)** western blot as a same gel. Several DIR oligomers can be distinguished. PNGase F band (36 kDa) is marked in (B) with an asterisk (*). Detection was done by stain-free technology.

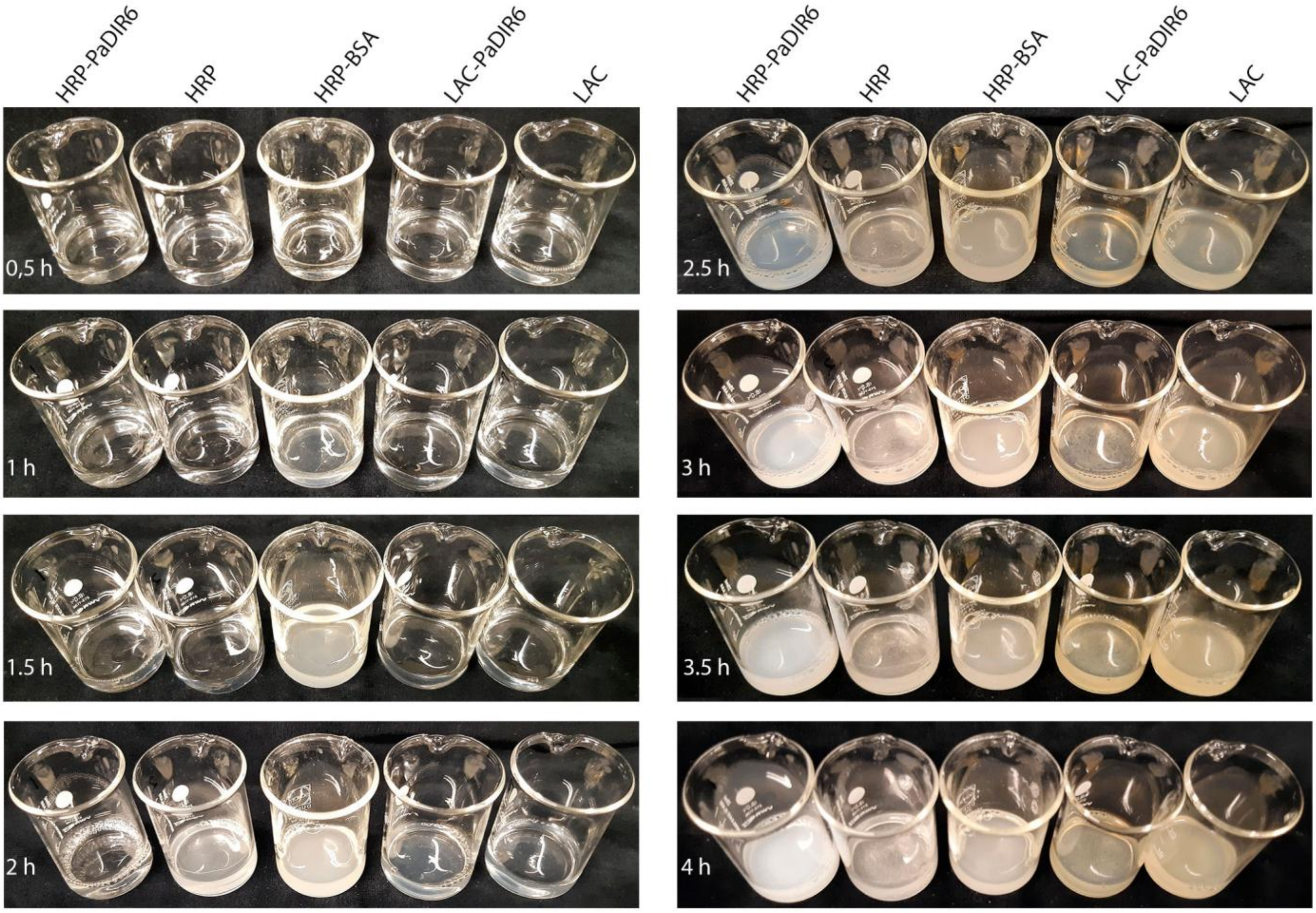

**Fig. S4. PaDIR6 does not induce earlier synthetic lignin (DHP) formation from coniferyl alcohol.** To investigate the effects of spruce dirigent protein PaDIR6 on visible polymer formation, a DHP production assay was conducted with a bulk method using horseradish peroxidase (HRP) and $H_2O_2$, or *Trametes hirsuta* laccase (both 13.3 nkat/mL) as an oxidative enzyme, with or without spruce DIR. Control reactions contained the corresponding volume of buffer or bovine serum albumin (BSA) supplementation. The beakers were photographed every 0.5 h. Lignin formation is visible as a white/beige compound in the reaction mixture.

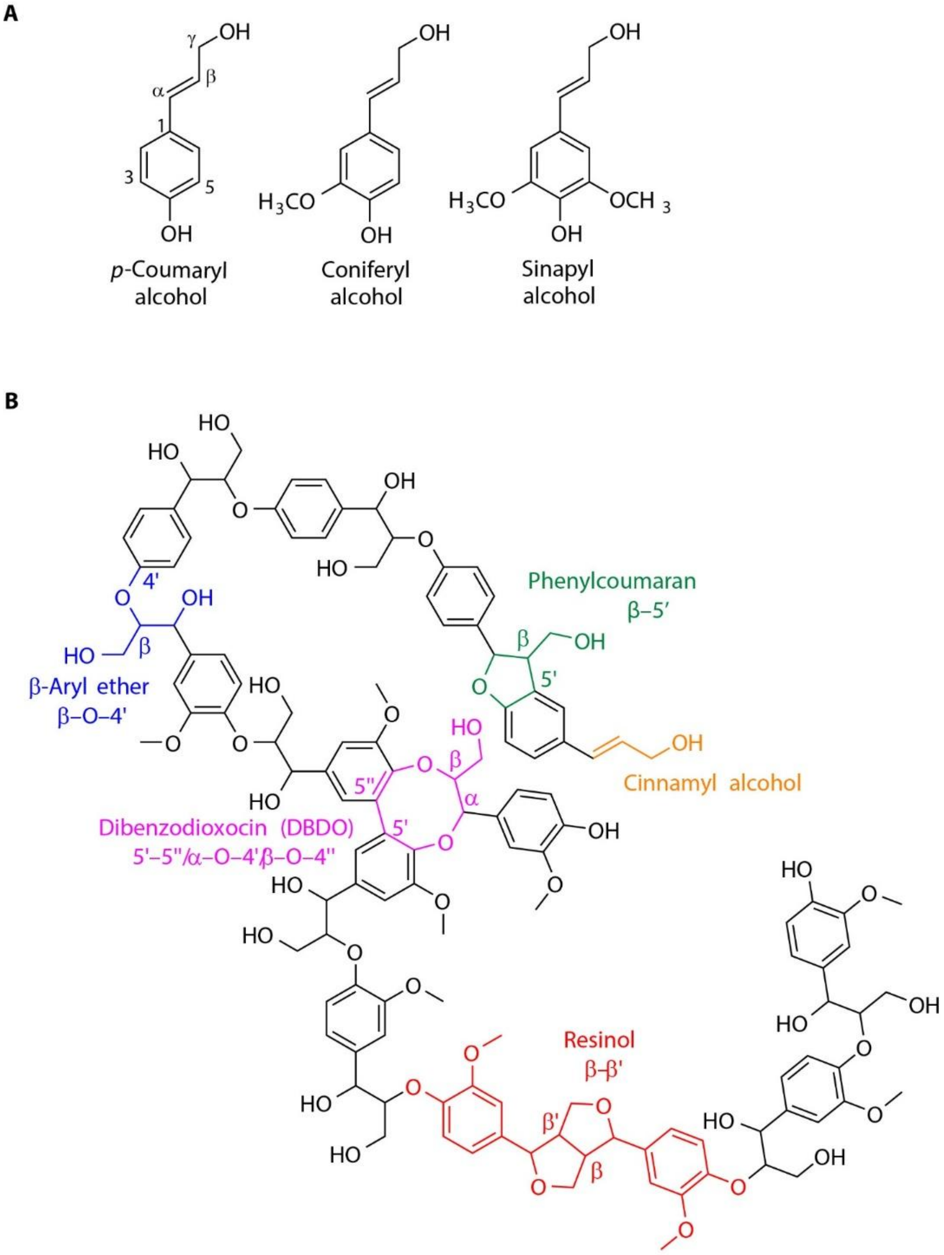

**Fig. S5**. **Structure of lignin. (A)** Three canonical monolignols involved in biosynthesis of lignins. **(B)** Model structure of softwood/gymnosperm lignin comprising of guaiacyl (G) units synthesized from coniferyl alcohol. Different linkages between subunits are named.

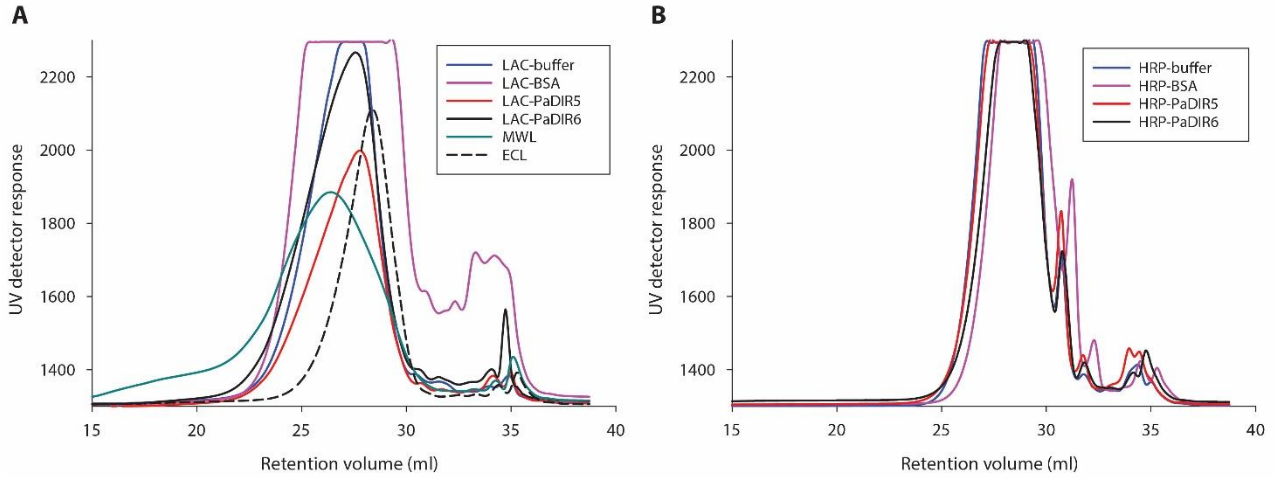

**Fig. S6. Spruce DIRs do not affect molecular weights of synthetic lignins (DHPs) at high activity of the oxidative enzyme as determined by size exclusion chromatography**. DHPs were produced from coniferyl alcohol with **(A)** *Trametes hirsuta* laccase (LAC) or **(B)** horseradish peroxidase (HRP) as oxidative enzymes (both 13.3 nkat/mL) supplemented with or without spruce DIR. Control DHPs were produced with the corresponding volume of buffer or bovine serum albumin (BSA) supplementation. Note: LAC-made DHPs prepared with DIR/BSA supplementation were not fully soluble in the solvent used, and the precipitate was centrifuged away before the SEC analysis with Method 1. MWL, milled wood lignin; ECL, extracellular lignin.

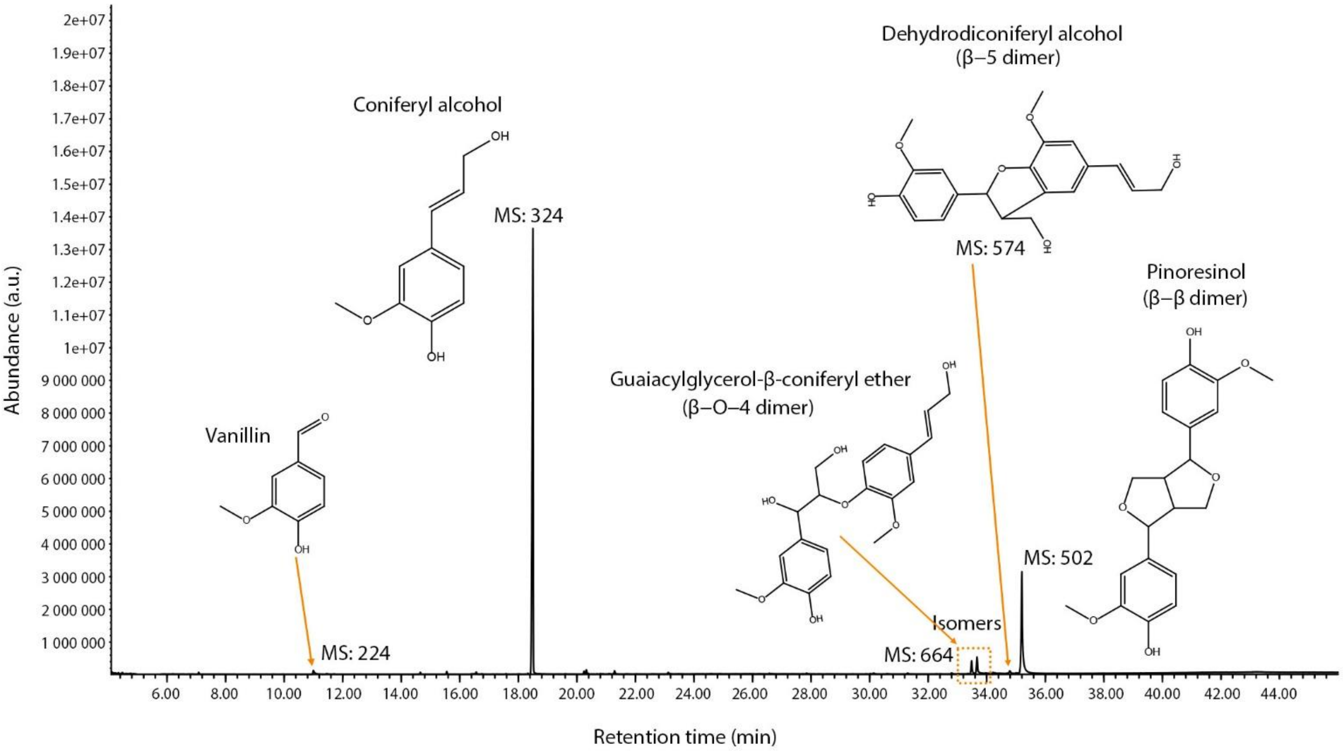

**Fig. S7. Coniferyl alcohol is still detectable in the soluble part of the synthetic lignin (DHP) production mixture after 24-h reaction time**. GC-MS spectrum of isolated phenolic compounds from a reaction containing horseradish peroxidase, $H_2O_2$, coniferyl alcohol and PaDIR6. The substrate, coniferyl alcohol, is still abundantly present. Also some dimers, such as pinoresinol, are detected.

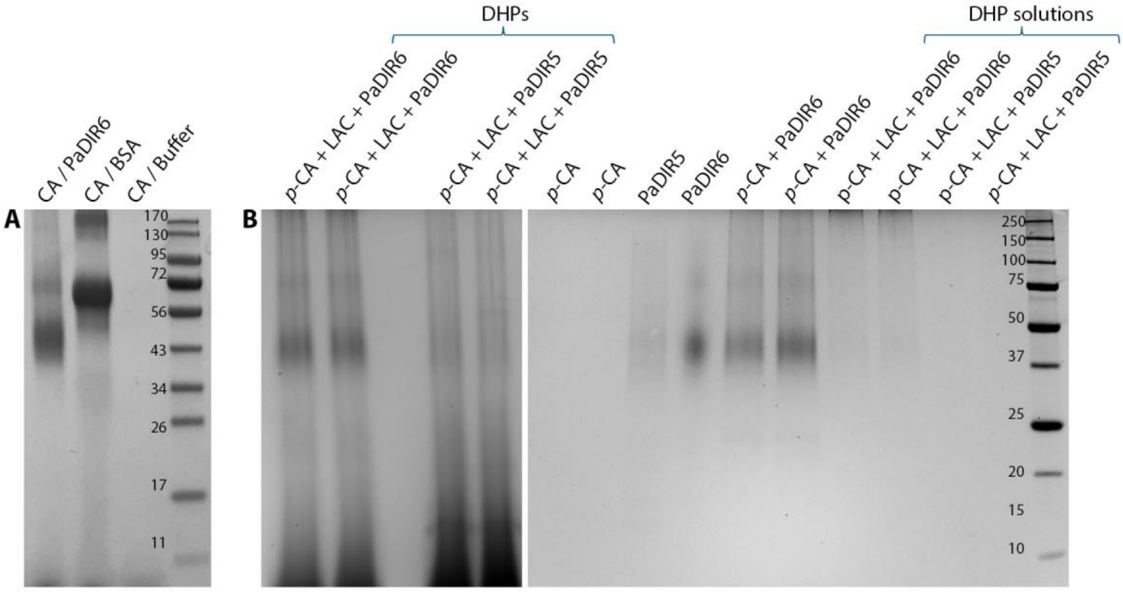

**Fig. S8. Spruce dirigent proteins (DIRs) bind to synthetic lignins (DHPs) during laccase-catalyzed production.** DHPs were produced from **(A)** coniferyl alcohol (CA), and **(B**) *p*-coumaryl alcohol (*p*-CA) using *Trametes hirsuta* laccase (LAC, 0.053 nkat/mL) supplemented with or without spruce DIR. Control DHPs contained the corresponding volume of buffer or bovine serum albumin (BSA). Freeze-dried DHPs were resuspended in 20 mM Na-acetate, pH 5, boiled for 10 min and run in SDS-PAGE gels. Solutions from the *p*-CA-DHP production mixtures were analyzed in another gel. Protein bands were detected with PageBlue staining (A), and stain-free technology (B). A strong signal in (B) near the lower edge of the gel is likely due to the migrating lignin polymer. LAC used as an oxidative enzyme migrates at ca. 62–65 kDa.

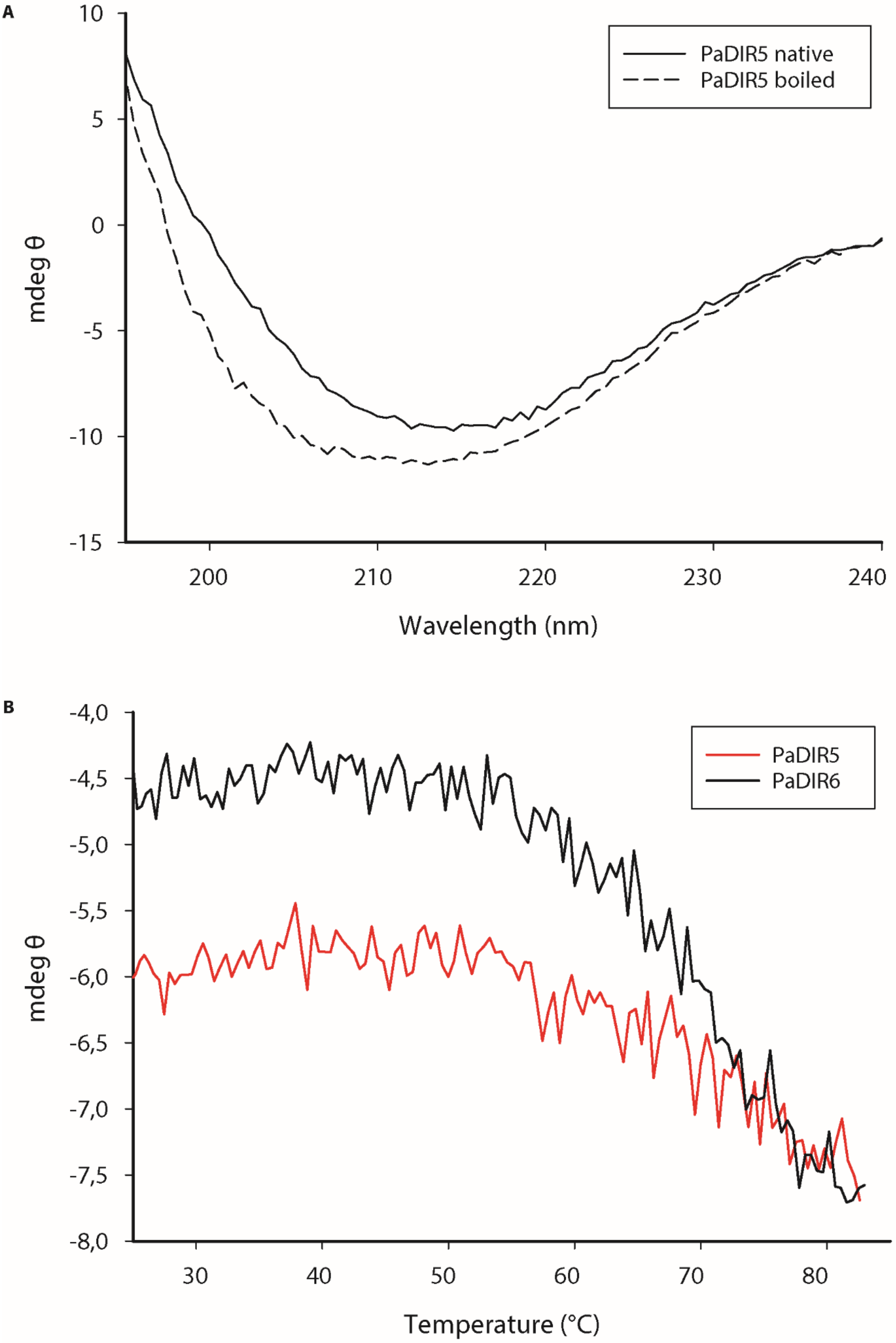

**Fig. S9. Boiling of PaDIR5 is associated with a negative shift in ellipticity in circular dichroism spectra. (A)** Circular dichroism (CD) spectra for the thermal denaturation assay of PaDIR5. The spectra were run for native and boiled (10 min) and subsequently cooled-down DIR. **(B)** Temperature ramping of PaDIR5 and PaDIR6. Measurement was carried out at 205 nm and temperature ramping was done with 1 °C per 0.5 min from 25–82.6 °C.

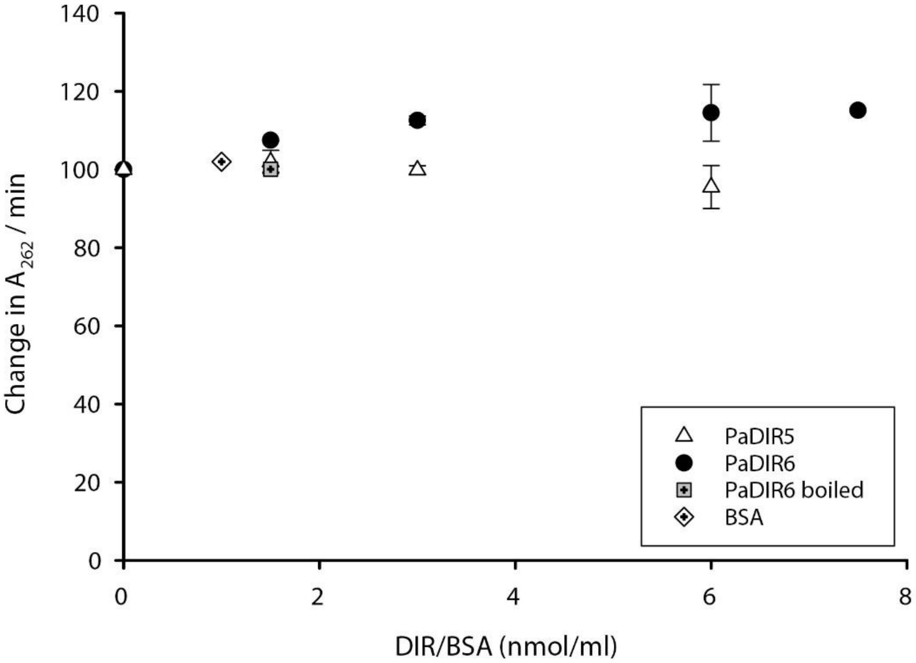

**Fig. S10. PaDIR6, but not PaDIR5, enhances horseradish peroxidase (HRP) activity *in vitro;* boiling abolishes this boosting.** Effects of spruce PaDIR5 and PaDIR6 and bovine serum albumin (BSA) on coniferyl alcohol oxidation by HRP as a comparison to the control reaction with no DIR/BSA addition. Results are from the spectrophotometric assay and reported as an initial absorbance change at 262 nm / min. Control value (no DIR/BSA addition in the reaction) was set as 100. Average (± stdev) of two experiments using DIRs from two independent protein batches.

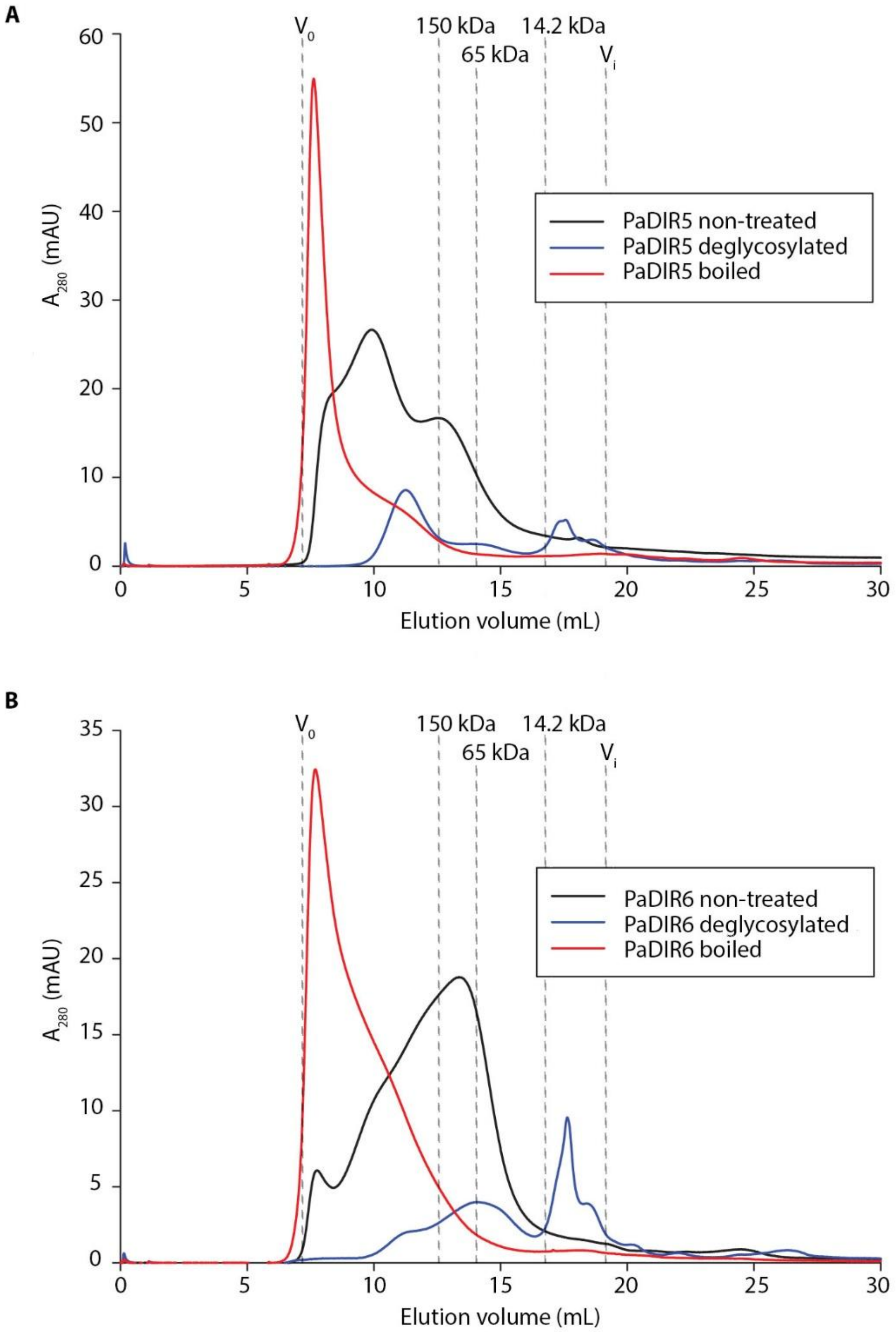

**Fig. S11. Spruce DIRs exist as several oligomers, and aggregate/multimerize after boiling as shown by analytical size exclusion chromatography (SEC). (A)** PaDIR5 and **(B)** PaDIR6 produced in *Pichia pastoris* were analyzed by SEC for molecular weight as non-treated, deglycosylated and boiled forms. Production in *P. pastoris* leads to heavy glycosylation as shown by clear shifts in the elution profile after deglycosylation with PGNase F in non-denaturing conditions. Boiling leads to clear increase in molecular weight and both DIRs elute in the void volume. Molecular markers were similarly analyzed and marked in the figure (bovine γ--globulin, 150 kDa (13.5 ml); BSA, 65 kDa (14.2 mL), lactalbumin 14.2 kDa (16.8 mL)). Void volume ($V_0$, 7.3 ml) and included volume ($V_i$, 19.3 ml) were determined by using exovesicles (*73*) and B12 vitamin (1.36 kDa) as markers, respectively.

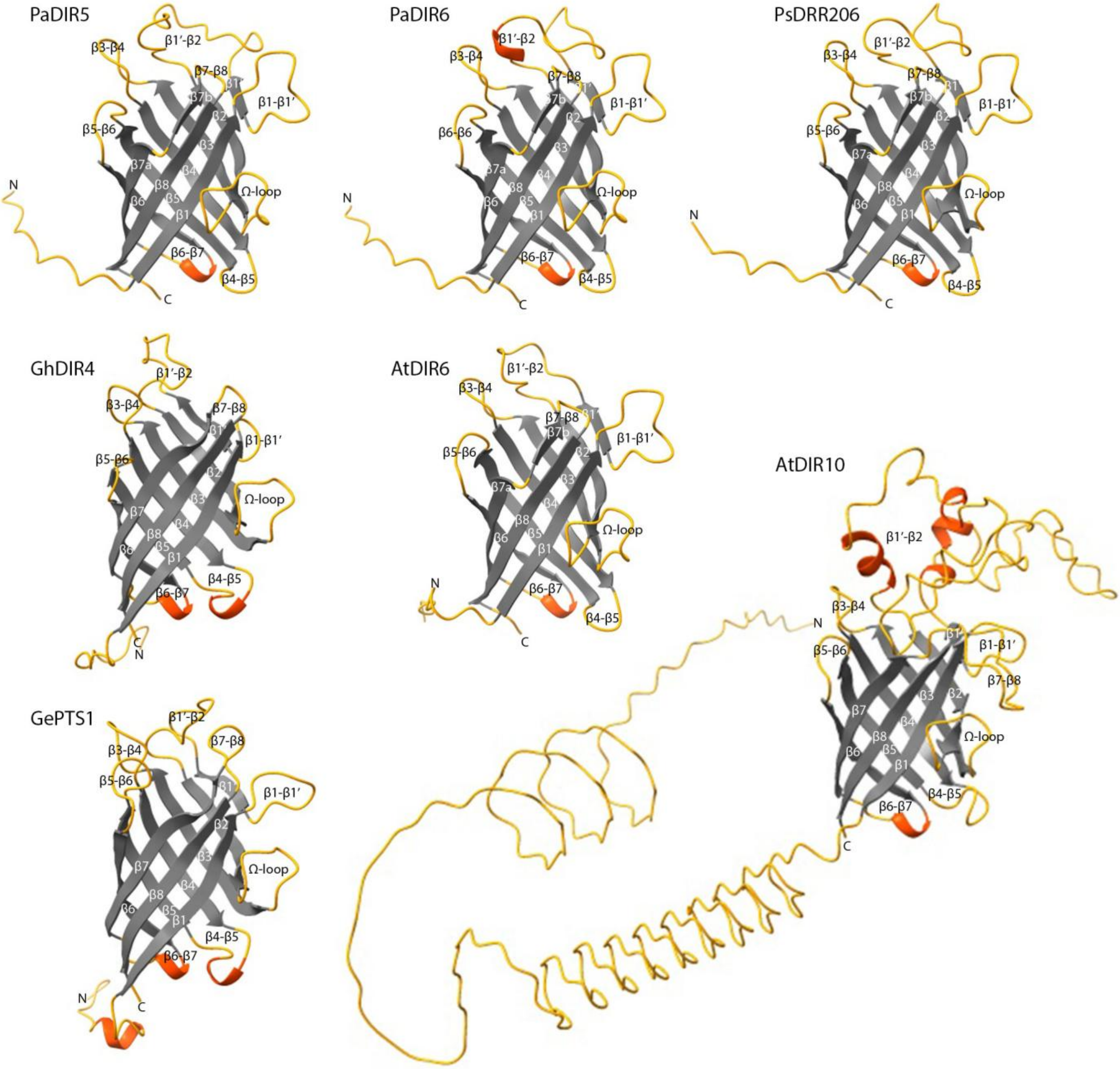

**Fig. S12. Predicted tertiary structures of Norway spruce PaDIR5 and PaDIR6.** Tertiary structures of (+)-pinoresinol-forming PsDRR206 and (–)-pinoresinol-forming AtDIR6 from the DIR-a subfamily, (+)-gossypol-forming GhDIR4 and pterocarpan synthase GePTS1 from the DIR-b/d subfamily, and a Casparian strip lignin-forming AtDIR10 from the DIR-e subfamily are also shown. β-strands and loops have been named. The structures were predicted with AlphaFold2 and visualized with ChimeraX.

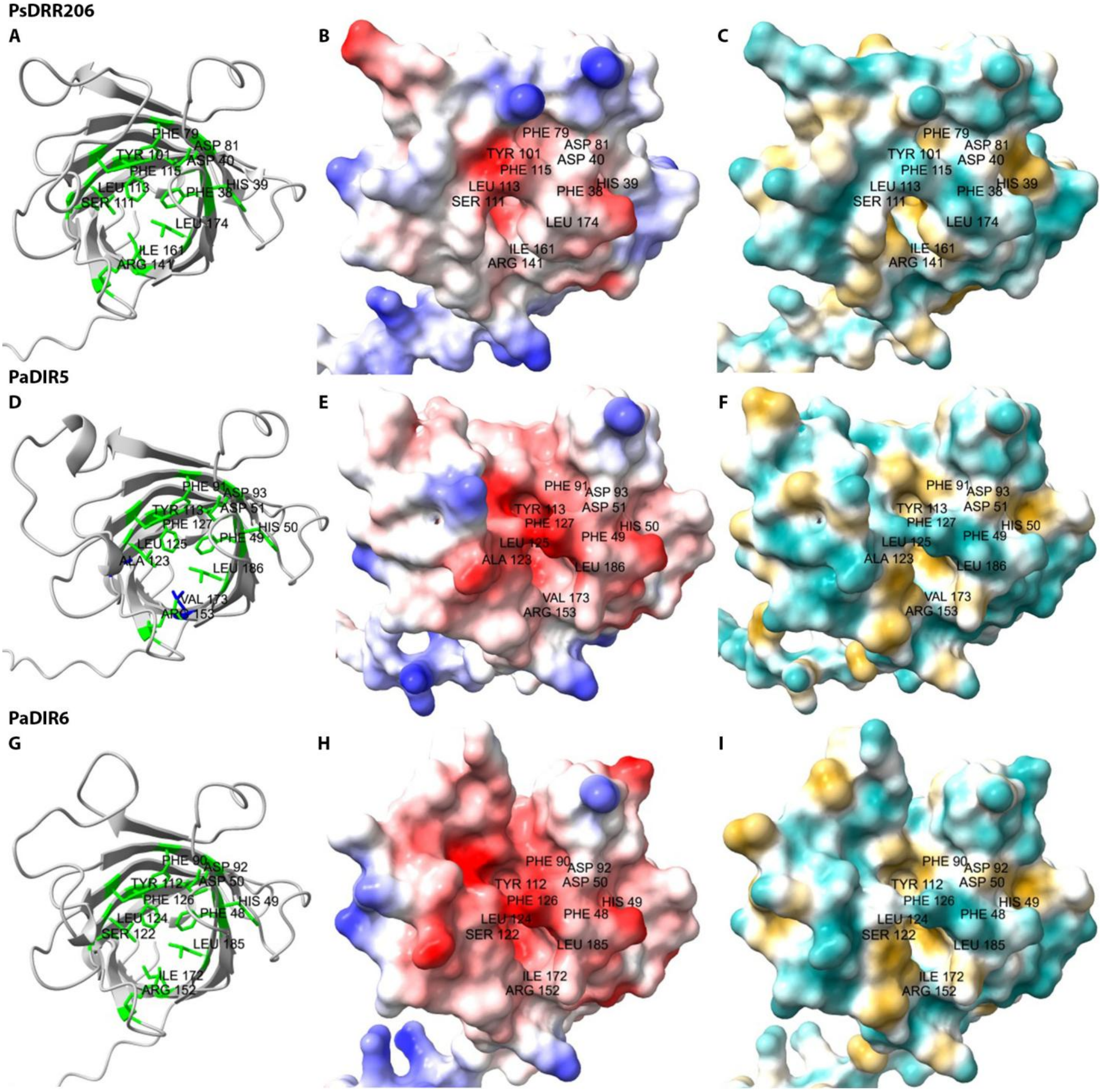

**Fig. S13. Important amino acid residues lining the binding pocket, and the topography of the active site in the tertiary structure model of (A–C) PsDRR206 and the corresponding residues in (D–F) PaDIR5 and (G–I) PaDIR6 models.** In PaDIR5 **(D)**, two altered residues, Ala123 and Val173, are highlighted in blue. The middle montages **(B, E, H)** are colored for electrostatic potential, where the coulombic electrostatic potential ranges from red for negative potential through white to blue for positive potential. The montages on the right **(C, F, I)** are colored for hydrophobicity, where molecular lipophilicity potential ranges from dark cyan (most hydrophilic) to white to dark goldenrod (most lipophilic). Details in the predicted topography of the pocket area in these three DIRs differ, but the size of the pocket appears the same. The binding pocket area seems uniformly lipophilic in the spruce DIRs and PsDRR206 according to a hydrophobicity profile, but differences in the electrostatic potential occur.

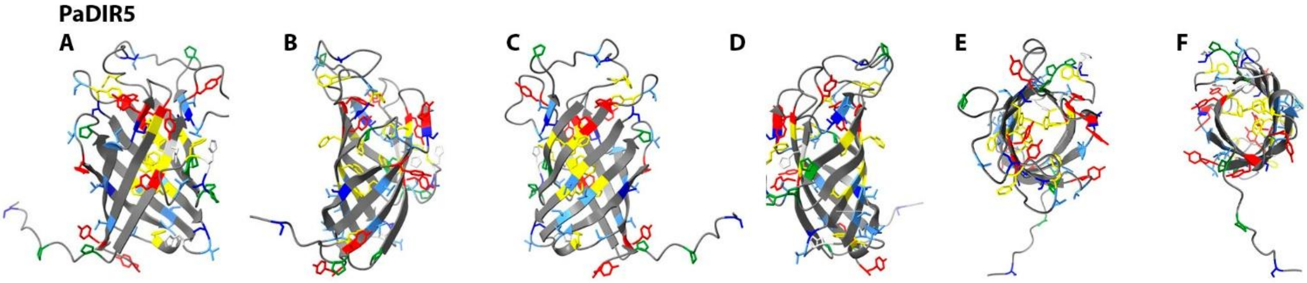

**Fig. S14. Amino acid residues putatively responsible for non-covalent binding to lignin placed in a predicted 3D model of PaDIR5.** The model is rotated around y-axis in 90-degree steps **(A–D)** and around the x-axis in 180-degree steps **(E–F)**. The amino acids are labeled with the following colors: His, light gray; Phe, yellow; Pro, green; Ser, blue; Thr, light blue; Tyr, red.

**A** MA_84713g0010

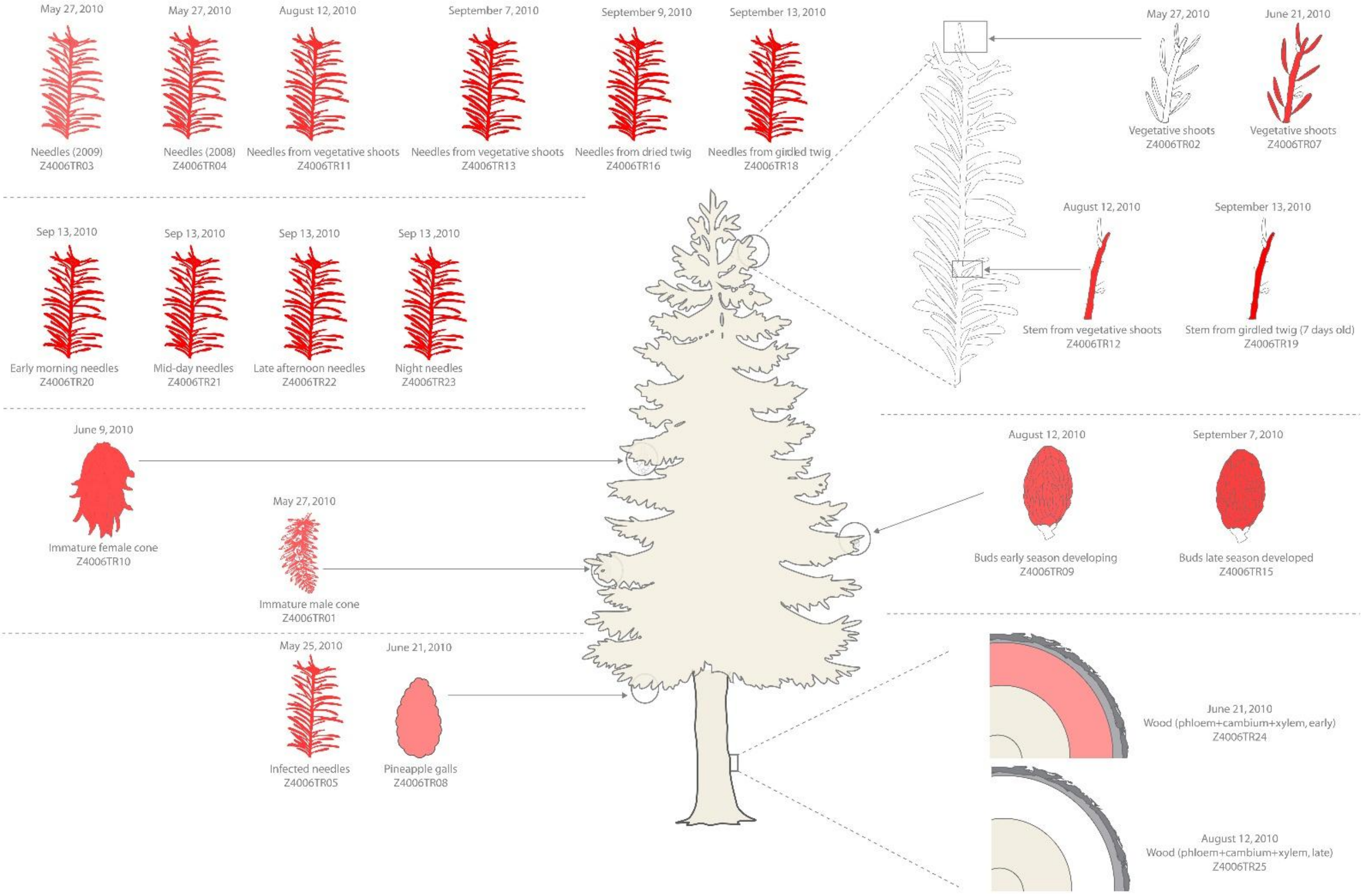

**B** MA_10436984g0050

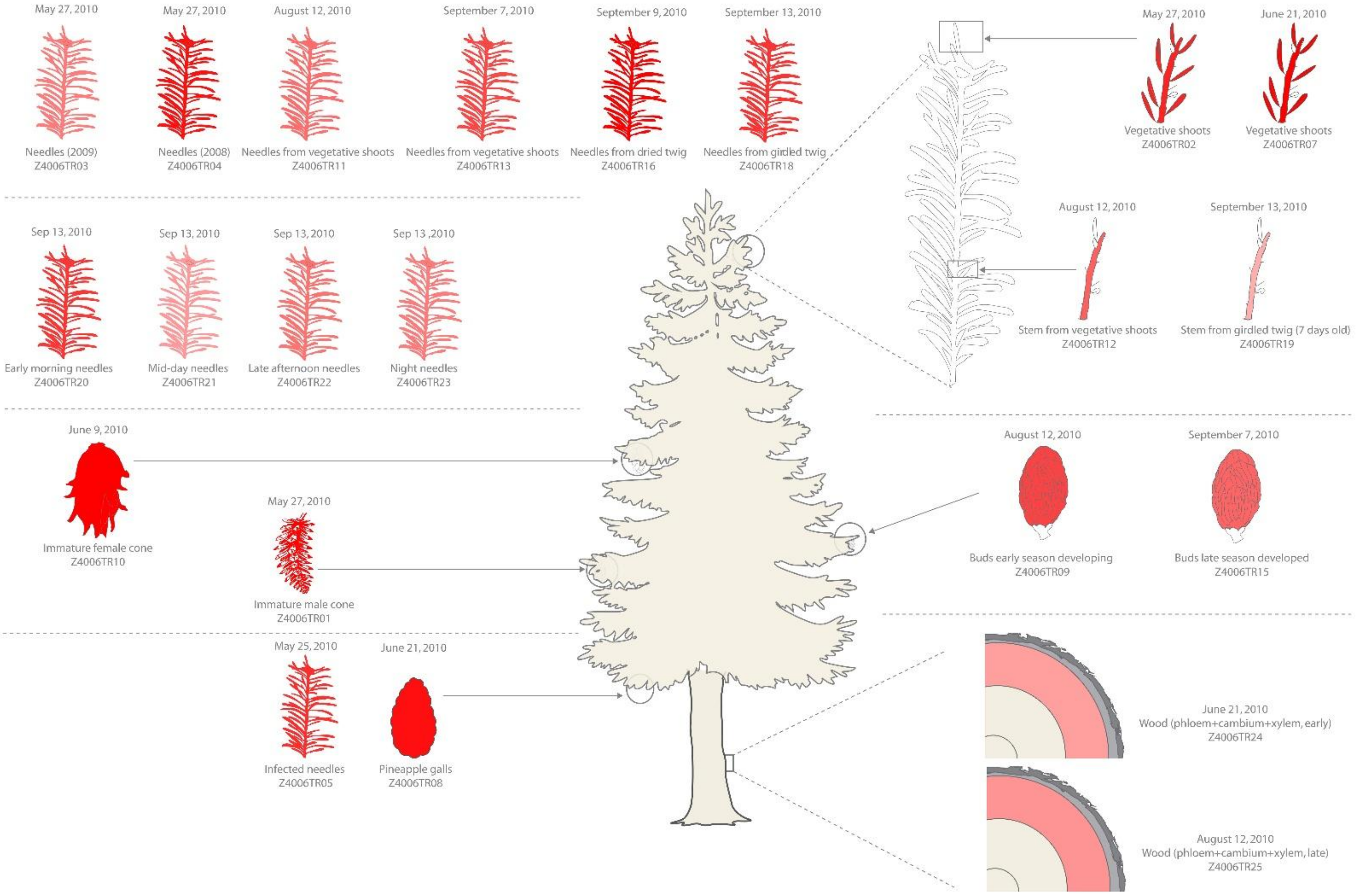

| **C** | **Absolute expression values (TPM, transcripts per kilobase million)** | |
| --- | --- | --- |
| **Spruce organ** | **PaDIR5** | **PaDIR6** |
| Immature male cone | 2.24 | 2.89 |
| Vegetative shoots | 0.00 | 2.56 |
| Needles (2009) | 2.19 | 1.59 |
| Needles (2008) | 2.73 | 2.76 |
| Infected needles | 2.69 | 2.46 |
| Vegetative shoots | 2.75 | 3.05 |
| Pineapple galls | 1.70 | 2.79 |
| Buds early season developing | 2.31 | 2.23 |
| Immature female cone | 2.47 | 3.06 |
| Needles from vegetative shoots | 2.83 | 1.75 |
| Stem from vegetative shoots | 2.83 | 1.91 |
| Needles from vegetative shoots | 3.35 | 2.20 |
| Buds late season developed | 2.63 | 1.85 |
| Needles from dried twig | 3.52 | 2.98 |
| Needles from girdled twig | 3.46 | 2.42 |
| Stem from girdled twig | 3.54 | 1.00 |
| Mid-day needles | 3.53 | 1.24 |
| Late afternoon needles | 3.48 | 1.69 |
| Night needles | 3.48 | 1.59 |
| Wood (phloem+cambium+xylem early) | 1.45 | 1.18 |
| Wood (phloem+cambium+xylem late) | 0.00 | 1.31 |
| Early morning needles | 3.42 | 2.39 |

**Fig. S15. Absolute expression of (A) *PaDIR5* and (B) *PaDIR6 in planta***. The data are retrieved from the PlantGenIE web resource (https://www.plantgenie.se/) (*48*), where ExImage provides an intuitive pictographic view of expression data across a diverse range of PlantGenIE datasets and shades the samples according to expression levels across multiple samples. Absolute expression values **(C)** have been generated by aligning RNA-seq reads to the reference genome and gene annotation with aligned read numbers then used to calculate TPM values.

**Table S1.** Proteins detected in the lignin-bound protein fraction of Norway spruce by proteomic analysis. An excel table.

**Table S2. Proteins detected in lignin-bound protein fraction of Norway spruce, and their annotated functions.** Number and average abundance of unique peptides in biological replicates “A”, “B” and “C” are also shown. Proteins shown are listed based on their putative role in lignin biosynthesis. A wider list of proteins detected is given in table S1. Proteins were identified with Orbitrap Astral MS using data-independent acquisition (DIA) and data-dependent acquisition (DDA) positive mode for analysis, respectively. Protein identification was conducted using *Picea abies* v1.0 genome database. Of dirigent proteins, MA_10436984g0050 (PaDIR6) was detected in exovesicles in Kankaanpää et al. (*28*).

| | | | Unique peptides, DDA | | | |
|---|---|---|---|---|---|---|
| **Protein ID** | **Unique peptides, DIA** | **Average abundance, DIA** | **A** | **B** | **C** | **Average abundance, DDA** |
| **Dirigent proteins** | | | | | | |
| MA_84713g0010 | 2 | 1.13E+05 | 2 | 2 | 0 | 6.31E+05 |
| MA_10436984g0050 | 6 | 1.03E+07 | | | | |
| MA_10430777g0010 | 2 | 1.39E+05 | 2 | 0 | 0 | 6.84E+04 |
| MA_442695g0010 | 5 | 6.65E+07 | 3 | 0 | 4 | 2.13E+06 |
| MA_9538474g0010 | 2 | 2.59E+05 | 2 | 2 | 0 | 5.25E+05 |
| MA_46983g0010 | 1 | 1.15E+04 | 1 | 1 | 0 | 3.47E+04 |
| MA_10435797g0010 | 4 | 8.58E+06 | | | | |
| MA_138397g0010 | | | 0 | 0 | 2 | 5.84E+05 |
| MA_8342156g0010 | | | 1 | 0 | 2 | 1.29E+06 |
| **Laccases** | | | | | | |
| MA_10428927g0020 | | | 1 | 1 | 0 | 4.17E+05 |
| MA_10432715g0010 | 2 | 5.54E+05 | 0 | 1 | 1 | 5.35E+04 |
| MA_185257g0010 | 1 | 4.65E+04 | | | | |
| MA_67291g0010 | 16 | 1.84E+07 | 4 | 9 | 2 | 3.29E+06 |
| MA_7231685g0010 | 2 | 1.28E+06 | | | | |
| MA_811078g0010 | 9 | 1.46E+07 | 2 | 2 | 4 | 3.62E+06 |
| MA_8210355g0010 | | | 1 | 1 | 0 | 6.21E+05 |
| MA_8866650g0010 | 2 | 1.79E+04 | | | | |
| MA_897132g0010 | 1 | 3.67E+07 | 1 | 1 | 0 | 8.17E+06 |
| MA_28768g0010 | 4 | 9.48E+04 | | | | |
| MA_10427033g0010 | 10 | 1.90E+07 | 4 | 2 | 1 | 7.79E+06 |
| MA_192698g0010 | 3 | 6.45E+06 | 1 | 1 | 1 | 8.02E+05 |
| MA_97119g0020 | 2 | 5.81E+04 | | | | |
| MA_208475g0010 | 3 | 9.00E+05 | 0 | 2 | 0 | 1.31E+04 |
| **Peroxidases** | | | | | | |
| MA_185360g0010 | 2 | 4.22E+05 | 1 | 0 | 2 | 7.52E+04 |
| MA_124869g0010 | 1 | 1.60E+05 | | | | |
| MA_207021g0010 | 2 | 3.40E+05 | 2 | 1 | 2 | 1.29E+06 |
| MA_502530g0010 | 10 | 4.87E+08 | 3 | 1 | 3 | 1.84E+06 |

| | | | | | | |
|---|---|---|---|---|---|---|
| MA_96757g0010 | 1 | 4.31E+05 | | | | |
| MA_10430929g0010 | 2 | 4.32E+06 | 1 | 1 | 2 | 8.62E+05 |
| MA_57932g0010 | 2 | 2.16E+05 | | | | |
| MA_10432379g0020 | 2 | 3.54E+05 | 1 | 0 | 2 | 1.75E+05 |
| MA_792979g0010 | 4 | 5.45E+06 | 2 | 0 | 3 | 1.38E+06 |
| MA_46801g0010 | 3 | 3.68E+06 | 0 | 0 | 2 | 1.23E+05 |
| MA_10427332g0010 | 2 | 4.01E+04 | | | | |
| MA_10432865g0020 | 6 | 1.29E+07 | 2 | 1 | 2 | 3.36E+06 |
| MA_66201g0010 | 2 | 3.90E+05 | | | | |
| MA_63239g0010 | 1 | 2.81E+04 | | | | |
| MA_10434028g0020 | 2 | 1.37E+06 | | | | |
| MA_10429012g0010 | 3 | 4.85E+06 | 0 | 0 | 4 | 9.71E+05 |
| MA_10227622g0010 | 2 | 4.47E+05 | 3 | 0 | 3 | 5.97E+05 |
| MA_10431332g0010 | 9 | 3.49E+07 | 3 | 3 | 3 | 7.62E+06 |
| MA_109058g0010 | 3 | 9.67E+04 | | | | |
| MA_166754g0010 | 2 | 1.49E+06 | 0 | 2 | 0 | 1.16E+05 |
| MA_179122g0010 | 2 | 6.55E+06 | 0 | 3 | 0 | 1.07E+05 |
| MA_195775g0010 | | | 1 | 0 | 2 | 1.85E+06 |
| MA_20223g0020 | 1 | 2.02E+05 | | | | |
| MA_3486g0010 | 9 | 3.31E+07 | 6 | 4 | 3 | 1.07E+07 |
| MA_45356g0010 | 2 | 4.68E+05 | 1 | 0 | 1 | 2.57E+05 |
| MA_119796g0010 | 3 | 1.09E+06 | 0 | 2 | 0 | 1.68E+05 |
| MA_10426026g0010 | 1 | 1.01E+06 | | | | |
| MA_10426168g0010 | 3 | 2.91E+05 | | | | |
| MA_10430613g0010 | 6 | 1.06E+07 | 5 | 4 | 3 | 7.39E+06 |

**Table S3**. Yields of synthetic lignins (DHPs) obtained in two separate DHP production experiments from coniferyl alcohol with horseradish peroxidase (HRP, 13.3 nkat/mL) with or without dirigent protein (DIR) supplementation. Control DHPs were produced with the corresponding volume of buffer, or bovine serum albumin (BSA) supplementation. The DHPs were freeze-dried and weighed. The results are expressed as a percentage of the initial mass of coniferyl alcohol (CA) used as a substrate. BSA, Bovine serum albumin. Batch 1, endwise method; Batch 2, bulk method. When two independent DHPs were synthesized in the same production experiment, the yield is given as an average ± SE ($n=2$). * Single DHP.

| **Lignin / Supplement** | **Yield (wt% of coniferyl alcohol)** | |
|---|---|---|
| | **Batch** | |
| | **1** | **2** |
| DHP / HRP-buffer | 32.6 ±7.0 | 12.4 * |
| DHP / HRP-BSA | 27.3 ± 5.3 | 21.2 * |
| DHP / HRP-PaDIR5 | 43.7 ± 0.4 | - |
| DHP / HRP-PaDIR6 | 45.7 ± 4.9 | 42.5 * |

**Table S4. Molecular weights of natural and synthetic lignin samples (DHPs) used for 2D NMR analysis determined by size exclusion chromatography** (Method 1). DHPs were produced from coniferyl alcohol with *Trametes hirsuta* laccase (LAC) or horseradish peroxidase (HRP) as an oxidative enzyme (both 13.3 nkat/mL) with or without dirigent protein (DIR) supplementation. Control DHPs were produced with addition of the corresponding volume of buffer or bovine serum albumin (BSA). ECL, extracellular lignin; MWL, milled wood lignin; RV, peak retention volume; Mn, number average molecular weight; Mw, weight average molecular weight; Mz, higher average molecular weight; Mp, peak maxima molecular weight; PDI (Mw/Mn), polydispersity index. The samples, which did not dissolve completely in the solvent before the SEC analysis, are marked with *.

| Lignin / Supplement | Peak RV (ml) | Mn (Da) | Mw (Da) | Mz (Da) | Mp (Da) | PDI |
| --- | --- | --- | --- | --- | --- | --- |
| MWL | 26.54 | 4 363 | 222 830 | 19 440 000 | 6 559 | 51.1 |
| ECL | 28.47 | 2 053 | 3 368 | 5 500 | 2 226 | 1.64 |
| DHP / HRP-buffer_1 | 28.49 | 1 939 | 2 824 | 4 013 | 2 201 | 1.46 |
| DHP / HRP-buffer_2 | 28.55 | 1 763 | 2 638 | 3 794 | 2 116 | 1.50 |
| DHP / HRP-BSA | 28.79 | 1 274 | 2 256 | 4 063 | 1 801 | 1.77 |
| DHP / HRP-PaDIR5_1 | 28.37 | 1 909 | 2 950 | 4 356 | 2 366 | 1.55 |
| DHP / HRP-PaDIR5_2 | 28.41 | 1 925 | 2 944 | 4 300 | 2 316 | 1.53 |
| DHP / HRP-PaDIR6 | 28.43 | 1 764 | 2 779 | 4 159 | 2 282 | 1.58 |
| DHP / LAC-buffer | 28.13 | 2 720 | 5 151 | 9 285 | 2 744 | 1.89 |
| DHP / LAC-BSA * | 27.68 | 3 852 | 6 846 | 12 986 | 3 595 | 1.78 |
| DHP / LAC-PaDIR5 * | 27.76 | 3 514 | 7 122 | 14 635 | 3 427 | 2.03 |
| DHP / LAC-PaDIR6 * | 27.60 | 3 926 | 8 605 | 21 780 | 3 755 | 2.19 |

**Table S5. Molecular weights of synthetic lignin samples (DHPs) determined by size exclusion chromatography. (A, B)** Method 2, **(C)** Method 3. DHPs were produced from coniferyl alcohol with *Trametes hirsuta* laccase (LAC) or horseradish peroxidase (HRP) as an oxidative enzyme at a dose of (**A**) 13.3 nkat/mL, and (**B**) 0.053 nkat/mL with or without dirigent protein (DIR) . Control DHPs were produced with addition of the corresponding volume of buffer or bovine serum albumin (BSA). **(C)** Molecular weights of reaction products produced with LAC (0.053 nkat/mL). Mn, number average molecular weight; Mw, weight average molecular weight; PDI, polydispersity index.

| **A** | | | |
|---|---|---|---|
| **Lignin / Supplement** | **Mn (Da)** | **Mw (Da)** | **PDI** |
| DHP / HRP-buffer | 1 621 | 2 029 | 1.25 |
| DHP / HRP-BSA | 1 687 | 2 111 | 1.25 |
| DHP / HRP-PaDIR6 | 1 704 | 2 131 | 1.25 |
| DHP / LAC-buffer | 2 974 | 5 027 | 1.69 |
| DHP / LAC-PaDIR5 | 2 809 | 3 941 | 1.40 |
| DHP / LAC-PaDIR6 | 2 802 | 3 993 | 1.42 |

| **B** | | | |
|---|---|---|---|
| **Lignin / Supplement** | **Mn (Da)** | **Mw (Da)** | **PDI** |
| DHP / LAC-buffer | 913 | 1 062 | 1.16 |
| DHP / LAC-BSA | 1 025 | 1 249 | 1.22 |
| DHP / LAC-PaDIR5 | 1 152 | 1 332 | 1.15 |
| DHP / LAC-PaDIR6 | 1 119 | 1 312 | 1.17 |

| **C** | | | |
|---|---|---|---|
| **Reaction** | **Mn (Da)** | **Mw (Da)** | **PDI** |
| CA only | 326 | 386 | 1.2 |
| CA + PaDIR6 (no LAC) | 327 | 395 | 1.2 |
| CA + LAC | 340 | 460 | 1.4 |
| CA + LAC + PaDIR6 | 617 | 936 | 1.5 |

**Table S6. PaDIR6 binds to various lignin polymers.** PaDIR6 binding to different polymers was analyzed by comparing protein band intensities of the supernatants obtained from the binding reactions on SDS-PAGE gels (see section Binding analyses). The intensity of the DIR band with the polymer was compared to that in the DIR band without the polymer, and a decrease in the intensity is presented as % of binding. Each binding experiment contained two technical replicates. For spruce lignin hydrolysate, the binding experiment was repeated, and the result is expressed as an average ± stdev.

| Substrate | Concentration (mg/mL) | Binding (%) |
|---|---|---|
| Birch inner bark lignin | 20 | 18 |
| Birch inner bark lignin, ground | 10 | 39 |
| Birch inner bark lignin, ground | 50 | 57 |
| Kraft lignin | 10 | 16 |
| Kraft lignin | 50 | 71 |
| Spruce lignin hydrolysate | 20 | 28 |
| Spruce lignin hydrolysate | 50 | 81±1 |
| Wheat straw lignin | 10 | 20 |
| Wheat straw lignin | 20 | 39 |
| Cellulose, microcrystalline | 20 | 0 |
| Cellulose, microcrystalline | 50 | 2 |
| Oat spelt xylan | 20 | 4 |
| Oat spelt xylan | 50 | 53 |
| Oat spelt xylan, ground | 50 | 34 |

**Table S7. Gene-specific primers used for cloning of dirigent protein cDNAs.** Primers were purchased from Integrated DNA Technologies (USA). Tm, melting temperature.

| Primer | Sequence | Tm |
| --- | --- | --- |
| Dirigent5_F | GATACTGATGGACCACTGC | 52.6 |
| Dirigent5_R | ACAGCATTTCGGAGCTTC | 52.9 |
| Dirigent6_F | GCAGCCTCTGTCCCTTATTG | 55.7 |
| Dirigent6_R | GAGGAGCTTCCACAAAATCG | 53.8 |
